# A mitoproteomic profiling of flavivirus-infected cells unveils the proviral role of PLA2G15 by altering lysosomal dynamics and lipid metabolism

**DOI:** 10.64898/2026.12.09.772720

**Authors:** Viviana Andrea Barragan Torres, Olus Uyar, Nicolas Tremblay, Anaïs Anton, Jonathan Einterz Owen, Yann Desfossés, Flavie Charbonneau, Océanne Mérette, Mathilde Broquière, Tania Charpentier, Andreas Pichlmair, Alain Lamarre, Christopher J Neufeldt, Pietro Scaturro, Laurent Chatel-Chaix

**Author notes:** These authors contributed equally to this work (Viviana Andrea Barragan Torres, Olus Uyar).

## Abstract

Dengue virus (DENV) and Zika virus (ZIKV), two flaviviruses of public health concern, alter mitochondrial morphodynamics and contacts with the endoplasmic reticulum (ER), thereby modulating mitochondrial functions for the benefit of replication. Considering this, we hypothesized that these viruses hijack mitochondria by modulating their composition and interactions with components of heterotypic organelles.

To investigate this, we performed a proteomic analysis of purified mitochondria from control and DENV- or ZIKV-infected cells, complemented by a RNAi phenotypic screening. This identified the lysosome-specific phospholipase PLA2G15 as a host factor positively regulating flavivirus replication. Notably, genetic knockdown and/or pharmacological inhibition of PLA2G15 impaired viral replication both in cell culture and in mouse brain *in vivo*. Furthermore, both DENV and ZIKV modified the expression profile of PLA2G15 via its cleavage by the viral protease NS3, supporting the idea that flaviviruses specifically target this host factor. Consistently, NS3-resistant PLA2G15 mutants inhibited viral replication while accumulating at virus-induced ER-derived organelles in which NS3 is enriched.

Most strikingly, live-cell imaging revealed that infected and PLA2G15-depleted cells showed altered lysosomal shape, positioning, and mobility, along with a global reduction in lysosome-mitochondria interactions. Consistent with a rewiring of PLA2G15 activity by flaviviruses, targeted lipidomic analyses showed that specific lipid species of bis(monoacylglycerol)phosphate (BMP), normally catabolized by PLA2G15, accumulate in infected cells in the vicinity of the NS3-positive viral ultrastructures.

We propose a model in which PLA2G15 functions as a host-dependency factor for DENV and ZIKV, modulating lysosomal dynamics and lysosome-mitochondria interactions, likely by regulating the metabolism of specific BMP species.

## INTRODUCTION

Dengue virus (DENV) and Zika virus (ZIKV), two genetically related viruses of public health concern, are transmitted to humans through the bite of infected *Aedes* mosquitoes and can cause severe diseases. DENV causes the most prevalent mosquito-borne viral disease worldwide and may lead to severe complications such as hemorrhagic fever and shock syndrome (Acosta *et al*, 2014; Bhatt *et al*, 2013). On the other hand, ZIKV can cause Guillain-Barré syndrome in infected adults. ZIKV can also be transmitted vertically from infected pregnant persons to their fetus. ZIKV can reach the fetal brain and infect glial and neural progenitor cells, resulting in alterations in brain development and eventually newborn microcephaly (Carod-Artal, 2018; Moore *et al*, 2017). Unfortunately, no antiviral treatments against either virus are available. Thus, it remains important to better understand the DENV and ZIKV life cycles and pathogenesis in order to identify novel therapeutic strategies.

DENV and ZIKV are enveloped positive-strand RNA viruses belonging to the *Flavivirus* genus in the *Flaviviridae* family. Following the entry of ZIKV into the target cells, the viral RNA genome (vRNA) is translated into a single protein product. This so-called polyprotein is subsequently cleaved by host and viral proteases to generate three structural proteins (i.e., Capsid (C), Envelope (E), and pre-membrane (prM) proteins) and seven non-structural proteins (NS1, NS2A, NS2B, NS3, NS4A, NS4B, and NS5). Non-structural proteins (including the RNA-dependent RNA polymerase NS5 and the protease-helicase NS3) are responsible for vRNA synthesis, while structural proteins, together with vRNA assemble new virions (Neufeldt *et al*, 2018). To maximize their life cycle, flaviviruses have evolved to establish a proviral cytoplasmic environment shortly after infection, notably through the induction of viral membranous replication organelles (vRO) by several non-structural proteins, with the contribution of host factors and specific RNA domains of the vRNA. Specifically, vRNA replication takes place within vesicle packets which results from invaginations of the endoplasmic reticulum (ER), while assembled virions accumulate as regular arrays in ER-derived large cisternae. In addition, convoluted membranes (CM, also named paracrystalline arrays), consisting of tightly wrapped accumulations of ER tubules, have also been observed in certain infected cell lines (Bily *et al*, 2015; Cortese *et al*, 2017; Gillespie *et al*, 2010; Junjhon *et al*, 2014; Miorin *et al*, 2013; Roosendaal *et al*, 2006; Welsch *et al*, 2009; Westaway *et al*, 1997). These ultrastructures, enriched in viral proteins such as NS3 protease, NS4B, and NS4A, seem not to be involved in vRNA synthesis, as they are devoid of double-stranded RNA (dsRNA) (Anton *et al*, 2021; Chatel-Chaix *et al*, 2016; Miller *et al*, 2007; Welsch *et al*., 2009), the replication intermediate were not detected in DENV-infected *Aedes* mosquito cells (Junjhon *et al*., 2014). Instead, their biogenesis has been proposed to indirectly promote vRNA replication by modulating cellular processes such as apoptosis, proteostasis, and innate immunity (Anton *et al*., 2021; Chatel-Chaix *et al*., 2016; Tabata *et al*, 2021). However, the mechanisms behind these cellular co-opting activities (including possibly others unidentified) and their relevance during pathogenesis remain to be better characterized. To facilitate this extensive ER remodelling, flavivirus infection results in major changes in the global lipidiomic profile (Elliott *et al*, 2023; Hehner *et al*, 2024; Leier *et al*, 2020; Mingo-Casas *et al*, 2023; Perera *et al*, 2012; Vial *et al*, 2020). However, these changes are unlikely to be restricted to the ER.

Indeed, consistent with this global rewiring of the cytoplasmic landscape, other endomembranous organelles than the ER, such as mitochondria, lipid droplets and peroxisomes, are also hijacked by DENV and ZIKV for the benefit of viral replication (Banducci-Karp *et al*, 2025; Barbier *et al*, 2017; Chatel-Chaix *et al*., 2016; Heaton & Randall, 2010; Hsia *et al*, 2024; You *et al*, 2015; Zhang *et al*, 2018). Most notably, we and others have shown that infection with these viruses alters the mitochondrial morphodynamics (Barbier *et al*., 2017; Chatel-Chaix *et al*., 2016; Yu *et al*, 2015). For instance, in infected liver cells, mitochondria exhibit an elongated morphology in the vicinity of CM while their physical contacts with the ER are disrupted (Barbier *et al*., 2017; Chatel-Chaix *et al*., 2016). These morphological alterations promote viral replication notably by modulating respiration as well as dampening virus-induced antiviral immunity and cell death (Anton *et al*., 2021; Chatel-Chaix *et al*., 2016; Freppel *et al*, 2025). Given that DENV and ZIKV infections modulate mitochondrial functions via poorly defined molecular mechanisms, this suggests that they achieve this by modifying the organelle’s composition and its interactions with cellular components. Indeed, the ER is not the only organelle that makes physical contact with mitochondria. Noteworthily, they can also associate with lysosomes via protein-protein tethering interactions (Cisneros *et al*, 2022; Peng *et al*, 2020; Wong *et al*, 2018). These heterotypic organelle contacts have been shown to modulate lysosome dynamics and acidity as well as calcium and lipid transfer from lysosomes towards mitochondria. However, whether this interface is targeted morphologically and functionally by DENV and ZIKV similarly to ER-mitochondria contact sites has never been reported.

In this study, we show that DENV and ZIKV infections result in changes in the composition and interactome of purified mitochondria. Subsequent analyses revealed that infection altered lysosomal dynamics, along with a global reduction in lysosome-mitochondria interactions. A complementary targeted RNAi phenotypic screening identified the lysosome-specific PLA2G15 phospholipase A2 group XV (PLA2G15, also known as LYPLA3 or LPLA2) as a host factor positively regulating flavivirus replication in cell culture and in mouse brain *in vivo*, while being targeted by the protease activity of the flavivirus protein NS3. Importantly, NS3-resistant PLA2G15 mutants reduced replication and accumulated in virus-induced CM where NS3 is enriched. Importantly, PLA2G15 depletion impaired mitochondria-lysosome contacts and lysosomal dynamics, highlighting a new function of this protein in the interplay between these two organelles. Consistent with a rewiring of PLA2G15 activity by flaviviruses, targeted lipidomic analyses showed that specific bis(monoacylglycerol)phosphate (BMP) lipid species, normally catabolized by PLA2G15, accumulate in infected cells near NS3-positive viral ultrastructures. Taken together, our data identify a new mechanism by which DENV and ZIKV modulate lysosomal dynamics and lysosome-mitochondria communication, likely through the regulation of the metabolism of specific lipid species.

## RESULTS

### DENV and ZIKV infection remodel the mitochondrial proteome

Considering the morphological and functional impacts of DENV and ZIKV infection, we hypothesized that these phenotypes are due to flavivirus infection-induced changes in the mitochondrial proteome. To study that, we performed label-free mass spectrometry (MS) on purified mitochondria isolated from Huh7.5 hepatocarcinoma cells infected with DENV serotype 2 16681s, ZIKV H/PF/2013 (a pathogenic strain from the Asian lineage), or ZIKV MR766 (an ancestral strain from the African lineage) two days post-infection, the peak of replication as we previously established (Freppel *et al*., 2025) (Fig. 1A). In parallel, cell lysates were also analyzed and used for normalizing the mitochondrial protein levels and correcting for potential infection-induced changes in total protein expression (see methods for details). Proteins exhibiting significant normalized enrichment or depletion in the mitochondrial fraction upon viral infection relative to the uninfected control condition (P value ≤ 0.01, ≥ 3-fold enrichment/depletion) were considered hits (Fig. 1A; Supplementary Fig. 1; Supplementary Table 1). We also included mitochondrial proteins whose total expression was altered upon DENV or ZIKV infection. We identified 194 proteins that met these criteria. To validate the mass spectrometry results, we examined representative depleted and enriched proteins by western blotting on purified mitochondrial samples. The changes observed for PLA2G15 and ALDH1B1 were consistent with the MS data, confirming the reliability of the screening approach (Fig. 1B). Comparison of the mitochondrial hits revealed that DENV-2 16681s exhibited the largest number of unique hits (65; Fig. 1C), whereas ZIKV H/PF/2013 and ZIKV MR766 displayed 27 and 58 unique hits, respectively. Eight hits were shared exclusively between DENV-2 16681s and ZIKV H/PF/2013, while six hits were common to all three infections. Overall, this indicates both virus-specific and conserved flavivirus-induced alterations in the mitochondrial proteome.

**Figure 1.**
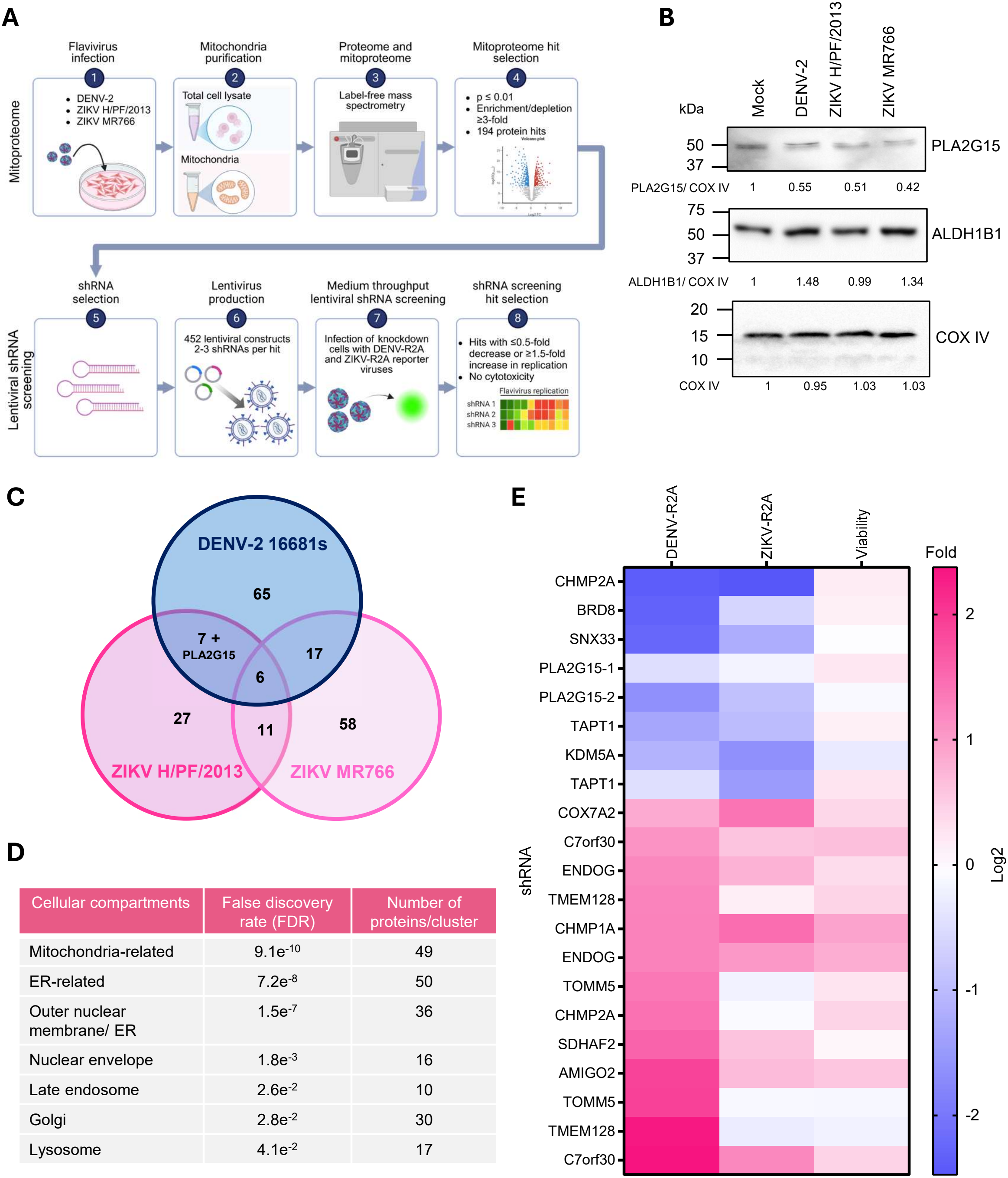
DENV-2 and ZIKV infections remodel the mitochondria-associated proteome. **(A)** Schematic representation of the experimental workflow. Huh7.5 cells were infected with DENV-2 16681s, ZIKV H/PF/2013, or ZIKV MR766 and subjected to mitochondrial purification followed by label-free proteomic analysis. Differentially abundant mitochondrial proteins were selected to generate a focused lentiviral shRNA library, which was subsequently screened using DENV-R2A and ZIKV-R2A reporter viruses to identify mitochondrial host factors involved in flavivirus replication. **(B)** Validation of mitochondrial enrichment/depletion by immunoblotting. Mitochondrial fractions isolated from mock-, DENV-2-, ZIKV H/PF/2013-, or ZIKV MR766-infected Huh7.5 cells were analyzed for PLA2G15 and ALDH1B1 levels. Protein abundance was normalized to COX IV and expressed relative to mock-infected cells. **(C)** Venn diagram showing the overlap of differentially abundant mitochondrial proteins identified in DENV-2 16681s-, ZIKV H/PF/2013-, and ZIKV MR766-infected cells. **(D)** Functional enrichment analysis of differentially abundant proteins identified in the mitochondrial proteome. Representative enriched cellular compartments, false discovery rate (FDR), and the number of proteins associated with each compartment are shown. **(E)** Heatmap showing the effects of individual shRNAs targeting candidate mitochondrial host factors on DENV-R2A and ZIKV-R2A replication in the primary lentiviral shRNA screen. Cell viability was assessed in parallel using an MTT assay. Values are expressed as fold change relative to cells transduced with a non-targeting control shRNA.

To gain insight into the cellular pathways represented by the 194 mitochondrial hits identified across all infection conditions, we performed gene ontology (GO) enrichment analysis. As expected, mitochondria-related proteins represented the most significantly enriched cellular compartment category (FDR = 9.1 × 10^-10^; 49 proteins, Fig. 1D). Additional enriched categories included ER-related proteins (50 proteins; FDR = 7.2 × 10^-8^), outer nuclear membrane/ER proteins (36 proteins; FDR = 1.5 × 10^-7^), nuclear envelope proteins (16 proteins; FDR = 1.8 × 10⁻³), Golgi proteins (30 proteins; FDR = 2.8 × 10^-2^), late endosome proteins (10 proteins; FDR = 2.6 × 10^-2^), and lysosomal proteins (17 proteins; FDR = 4.1 × 10^-2^). This supports an extensive remodeling of mitochondria during flavivirus infection as well as a modulation of their interactions with other intracellular organelles during flavivirus infection. This is consistent with our previous study that DENV and ZIKV alter ER-mitochondria contact sites (Freppel *et al*., 2025). Moreover, this further suggests that the infection impacts other heterotypic organelle interactions, such as those with lysosomes.

### DENV and ZIKV modulate lysosomal dynamics and contacts with mitochondria

Based on the enrichment of lysosome-associated proteins in the mitochondrial hit dataset (Fig. 1D), we investigated the impact of flavivirus infection on the interplay between mitochondria and lysosomes. To investigate this, we first carried out live-cell imaging of lysosomes and mitochondria in Huh7.5 cells, infected or not, and treated with MitoTracker and LysoTracker. Consistent with previous reports (Chatel-Chaix *et al*., 2016), both DENV-2 and ZIKV infections induced elongation of the mitochondrial network compared to uninfected cells, especially at the cell periphery. Lysosomes in contact with mitochondria and moving along their surface could be readily observed. In contrast, the perinuclear region of the infected cells (where replication complexes typically accumulate) showed clusters of lysosomes that were barely mobile. This was particularly obvious in the case of ZIKV infection, which is known to induce a cage-like replication compartment (Cortese *et al*., 2017) (Fig.2A; Supplementary Videos 1-3).

**Figure 2.**
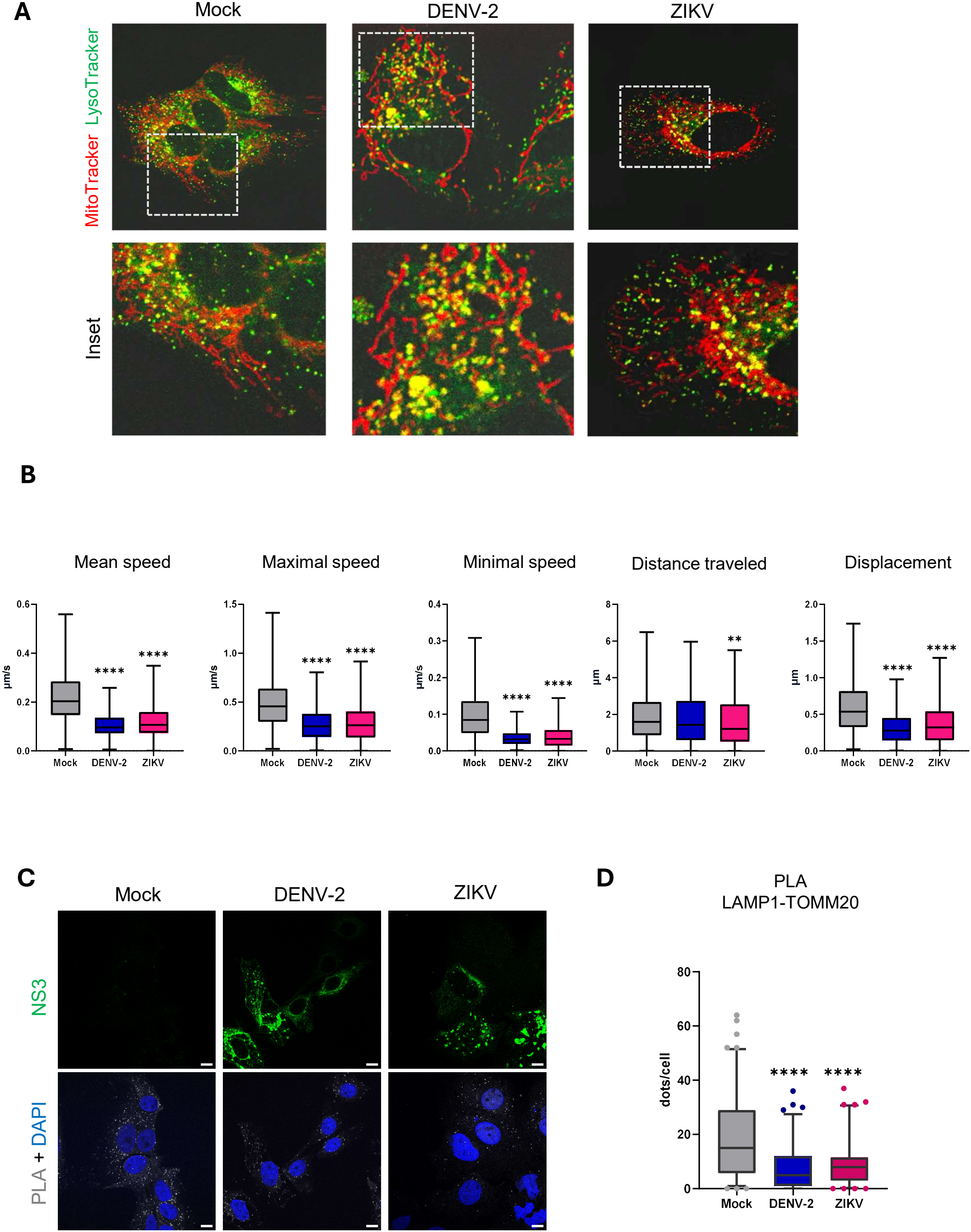
DENV-2 and ZIKV infection alter lysosomal dynamics and decrease mitochondria-lysosome contact sites. **(A)** Representative image extracted from live-cell imaging videos of mock-, DENV-2-, or ZIKV-infected Huh7.5 cells stained with LysoTracker Green and MitoTracker Red. Videos were acquired 48 h post-infection. **(B)** Quantification of lysosomal motility parameters in mock-, DENV-2-, or ZIKV-infected cells. Mean speed, maximum speed, minimum speed, total distance traveled, and displacement were determined using the TrackMate plugin in Fiji to analyze LysoTracker-positive individual vesicles. Box plots represent pooled lysosome tracks from three independent biological replicates. Statistical significance was determined using a Kruskal-Wallis test. **P < 0.01, ****P < 0.0001. **(C)** Representative confocal microscopy images of mitochondria-lysosome contact sites detected by proximity ligation assay (PLA) using TOMM20 and LAMP1 antibodies in mock-, DENV-2-, or ZIKV-infected Huh7.5 cells. Viral infection was confirmed by immunostaining for NS3 (green). Nuclei were stained with DAPI (blue). Scale bars,10 µm. **(D)** Quantification of TOMM20-LAMP1 PLA signals shown in panel C. PLA puncta were quantified on a per-cell basis. Statistical significance was determined using a Kruskal-Wallis test followed by Dunn’s multiple comparisons test. ****P < 0.0001.

To quantify these alterations in lysosomal dynamics, trajectories of individual lysosomes (*i.e.*, not in clusters) were analyzed from the live-cell imaging of LysoTracker-treated cells (Supplementary Videos 4-6) using the TrackMate plugin in Fiji. This analysis revealed a significant reduction in lysosomal motility following flavivirus infection, as reflected by decreased mean, maximal, and minimal speeds, as well as reduced displacement with minimal impact on the distance traveled (Fig. 2B). Taken together, these results suggest that lysosomes retain the ability to move but are spatially constrained, resulting in local movement within restricted intracellular regions rather than efficient long-range trafficking.

Considering our proteomic data and that mitochondria-lysosome interactions were reported to influence lysosomal and mitochondrial dynamics (Peng *et al*., 2020; Tian *et al*, 2026; Wong *et al*., 2018), we next investigated whether flavivirus infection affects mitochondria-lysosome contact sites. To quantify them, we performed a proximity ligation assay (PLA) using the lysosomal LAMP1 and mitochondrial marker TOMM20 surface proteins. This marker pair was previously validated for the detection of mitochondria-lysosome contacts (Wong *et al*., 2018). Specificity controls of this assay showed that the PLA dots colocalized with both lysosomes and mitochondria as expected, while no signal was detected when one of either primary antibody was omitted in the assay (Supplementary Fig. 2A). Strikingly, DENV-2 and ZIKV infections resulted in a marked reduction in LAMP1-TOMM20 PLA puncta abundance per cell compared to uninfected cells, indicating a significant decrease in mitochondria-lysosome contact sites (Fig. 2C, D). Importantly, this phenotype was not attributable to a reduction in lysosome abundance, as flavivirus infection did not impede the expression of either lysosomal proteins (LAMP1 and LAMP2) or mRNAs encoding the lysosome biogenesis factors (TFEB and TFE3) (Supplementary Fig. 2B-E). Together with the reduced lysosomal motility observed by live-cell imaging, these findings support that flavivirus infection alters lysosome positioning, dynamics and interactions with mitochondria.

### PLA2G15 is a host dependency factor of DENV and ZIKV infection

Given the marked alterations in lysosomal dynamics and mitochondria-lysosome interactions observed during flavivirus infection, we next sought to identify host factors involved in flavivirus replication that could potentially contribute to these phenotypes. Specifically, we assessed the potential role of the proteins whose mitochondrial association or localization was impaired in infected Huh7.5 cells as revealed by our mitoproteome analysis. We carried out a targeted RNAi screening using 453 lentivirally expressed shRNAs directed against 194 mitoproteomic hits (2-3 shRNA/gene; Fig. 1A). Following this screening, hits were identified as genes whose depletion resulted in a ≥ 50% decrease or a ≥1.5-fold increase in viral replication, as measured by luciferase assays following infection with Rluc-encoding DENV-R2A and ZIKV-R2A reporter viruses, without notable impact on cell proliferation and/or viability (≥ 80%; Fig. 1E; Supplementary Table 2). Among the 35 host factor hits, PLA2G15 was of particular interest because it is a lysosomal phospholipase that regulates lipid degradation and lipid homeostasis within the endolysosomal system, and its abundance in the mitochondrial fraction was decreased during infection. To validate PLA2G15 contribution to DENV and ZIKV replication, we first confirmed PLA2G15 knockdown efficiency using two different shRNAs at both protein and mRNA levels (Fig. 3A, B). Importantly, following infection with wild-type ZIKV and DENV-2, PLA2G15 depletion resulted in marked reductions in both viral particle production and intracellular viral RNA levels for both viruses (Fig. 3C, F) compared to cells transduced with the control shRNA (shNT). Thus, confirming the host-dependency role revealed by the RNAi screening. Comparable reductions in DENV-2 and ZIKV replication upon knockdown were also observed in infected normal human astrocytes (NHA) and A549 cells, indicating that the requirement for PLA2G15 is not restricted to Huh7.5 cells (Supplementary Fig. 3A-B).

**Figure 3.**
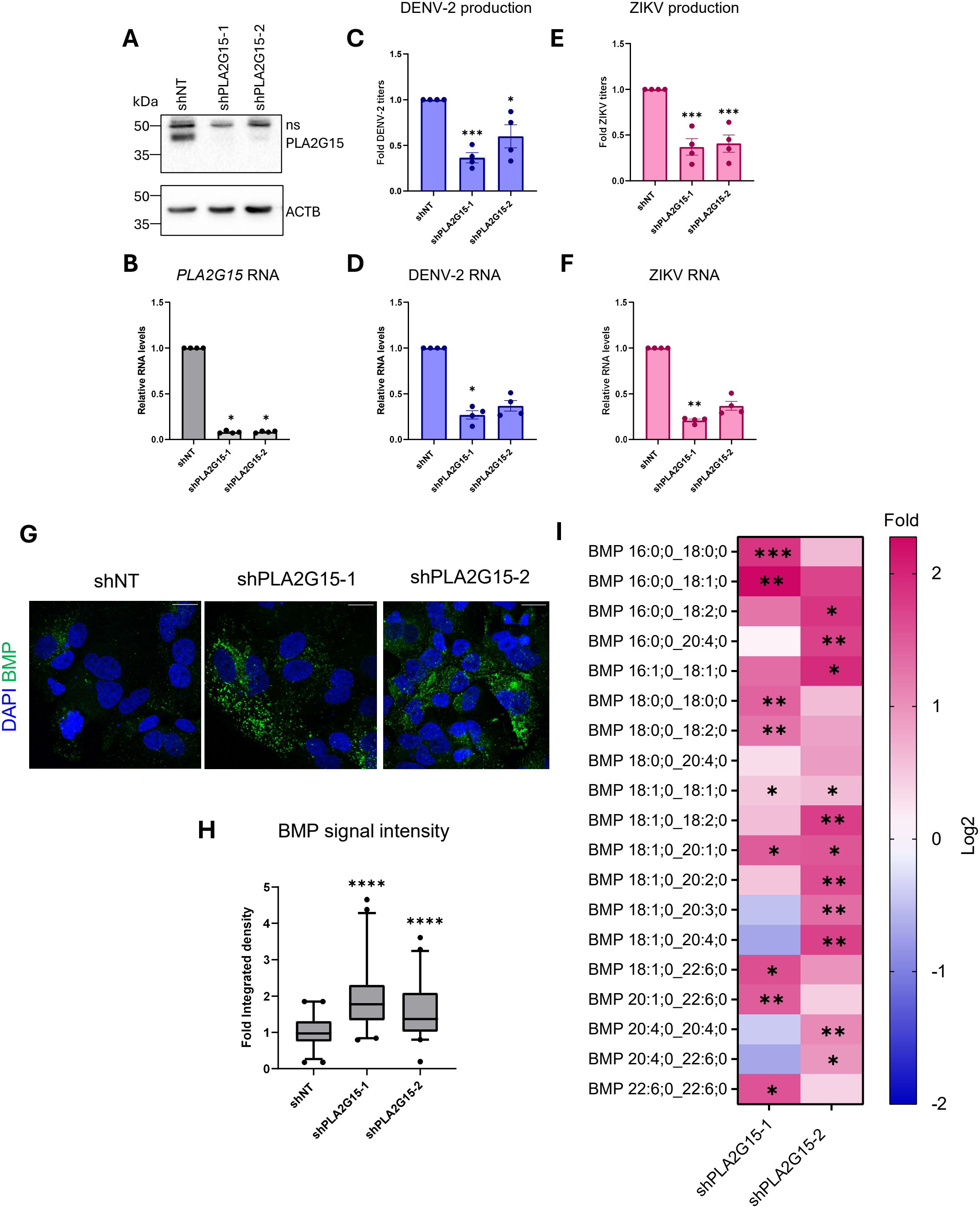
PLA2G15, a BMP-catabolizing enzyme, is a host-dependency factor for DENV-2 and ZIKV infection and a regulator of mitochondrial morphodynamics. **(A)** Validation of PLA2G15 knockdown in Huh7.5 cells transduced with two independent shRNAs targeting PLA2G15. PLA2G15 protein levels were assessed by immunoblotting. ACTB was used as a loading control. **(B)** RT-qPCR quantification of PLA2G15 mRNA levels in cells transduced with shPLA2G15-1 or shPLA2G15-2. Gene expression was normalized to HPRT and expressed relative to shNT-transduced cells. Data are presented as mean ± SEM from four independent biological replicates. Statistical significance was determined using a Kruskal-Wallis test. *P < 0.05. **(C, E)** Effect of PLA2G15 depletion on DENV-2 (C) and ZIKV (E) replication. Huh7.5 cells transduced with the indicated shRNAs were infected with DENV-2 16681s or ZIKV H/PF/2013. Infectious viral particle production was quantified by plaque assay and expressed relative to shNT-transduced cells. Data are presented as mean ± SEM from four independent biological replicates. Statistical significance was determined using a one-way ANOVA. *P < 0.05, ***P < 0.001. **(D, F)** RT-qPCR quantification of DENV-2 (D) and ZIKV (F) RNA levels in shNT-, shPLA2G15-1-, or shPLA2G15-2-transduced cells. Viral RNA levels were normalized to HPRT and expressed relative to shNT-transduced cells. Data are presented as mean ± SEM from four independent biological replicates. Statistical significance was determined using a Kruskal-Wallis test. *P < 0.05, **P < 0.01. **(G)** Representative confocal microscopy images of BMP staining (green) in shNT-, shPLA2G15-1-, or shPLA2G15-2-transduced Huh7.5 cells. Nuclei were stained with DAPI (blue). Scale bars, 20 μm. **(H)** Quantification of BMP signal intensity shown in panel G. BMP signal was measured as integrated density and normalized to the shNT control condition. A minimum of 50 cells per condition were quantified across three independent biological replicates. Statistical significance was determined using a Kruskal-Wallis test. ****P < 0.0001. **(I)** Heatmap showing changes in individual BMP species following PLA2G15 depletion. Values are expressed as fold change relative to shNT-transduced cells. Statistical significance was determined using a one-way ANOVA. *P < 0.05, **P < 0.01, ***P < 0.001.

### PLA2G15 is a BMP-catabolizing enzyme that regulates lysosome-mitochondria dynamics

Interestingly, previous conflicting studies reported opposite roles for PLA2G15 in the metabolism of a lysosome-specific lipid species, namely bis(monoacylglycero)phosphate (BMP). Indeed, this enzyme was described as either a BMP hydrolase or a BMP-synthesizing enzyme (Chen *et al*, 2023; Nyame *et al*, 2025). Given these discrepancies and to gain insight into the proflaviviral role of PLA2G15, we quantified BMP abundance by confocal microscopy in Huh7.5 cells using anti-BMP antibodies. PLA2G15 depletion by either shRNA resulted in a marked increase in BMP staining intensity, (Fig. 3G, H), confirming that PLA2G15 functions predominantly as a BMP-catabolizing enzyme, as reported by the latest studies (Nyame *et al*., 2025). To determine whether the increase in BMP abundance observed upon PLA2G15 depletion was restricted to specific BMP species or reflected a broader perturbation of BMP homeostasis, we performed a targeted lipidomic analysis. PLA2G15 depletion resulted in the accumulation of multiple BMP species spanning a wide range of acyl chain compositions, including both short- and long-chain species (Fig. 3I; Supplementary Fig. 4A). These findings indicate that loss of PLA2G15 induces broad remodeling of the BMP lipidome rather than selectively affecting a limited subset of BMP subspecies.

To further characterize the consequences of PLA2G15 depletion, we next investigated whether this enzyme also contributes to the regulation of mitochondrial biology, since it was identified as a modulated hit in our mitoproteome analysis (Fig. 1B). Quantitative analysis of mitochondrial morphology by confocal microscopy revealed that PLA2G15 depletion significantly altered mitochondrial network organization. In particular, aspect ratio and form factor significantly decreased, indicating increased mitochondrial fragmentation. This phenotype was accompanied by a reduction in mean branch length from a median length of 0.95 μm to 0.80 μm, whereas the number of branches per mitochondrion remained relatively stable (Supplementary Fig. 3C, D). As quality controls for this quantification approach, we confirmed mitochondrial fragmentation and elongation when MFN2 mitofusin and the fission factor DRP1 were knocked down, respectively (Supplementary Fig. 5A, B). Despite these marked changes in mitochondrial morphodynamics, PLA2G15 depletion did not significantly affect mitochondria-associated basal, ATP-linked, or maximal respiration as measured using the Seahorse technology in living cells (Supplementary Fig. 5C).

Having established that PLA2G15 depletion alters mitochondrial morphodynamics, we next investigated its impact on lysosomal dynamics. To this end, PLA2G15-depleted Huh7.5 cells were labeled with LysoTracker and subjected to live-cell imaging. Qualitative analysis of the time-lapse recordings revealed a marked accumulation of lysosomes in perinuclear clusters in PLA2G15 knocked-down cells (Fig.4A; Supplementary videos 7-9). Moreover, subsequent quantification demonstrated that PLA2G15 depletion resulted in an impairment of lysosomal motility with significant reductions in mean, maximal, and minimal lysosomal speed, as well as total distance travelled and displacement (Fig. 4B). Thus, loss of PLA2G15 largely recapitulated the lysosomal motility defects observed during DENV-2 and ZIKV infection (Fig. 2B). Together, these findings demonstrate that PLA2G15 is required for maintaining lysosomal dynamics, positioning, and intracellular distribution.

**Figure 4.**
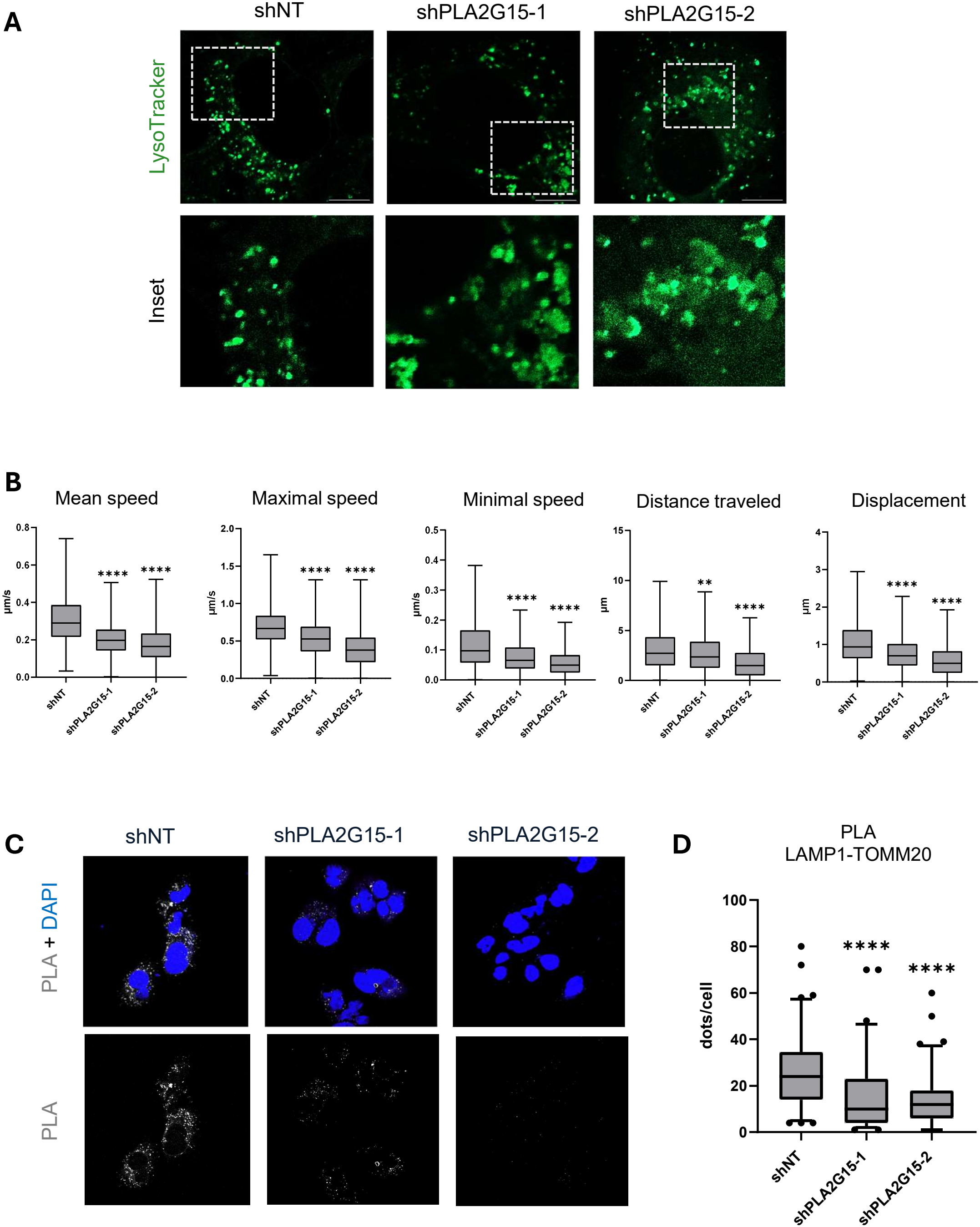
PLA2G15 regulates lysosomal dynamics and mitochondria-lysosome contact sites. **(A)** Representative micrographs of lysosomes in shNT-, shPLA2G15-1-, or shPLA2G15-2-transduced Huh7.5 cells stained with LysoTracker Green extracted from live-cell imaging data. White and red arrows highlight representative lysosomes tracked over time. Time is indicated in seconds. Scale bars, 20 μm. **(B)** Quantification of lysosomal motility parameters in shNT-, shPLA2G15-1-, or shPLA2G15-2-transduced cells. Mean speed, maximum speed, minimum speed, total distance traveled, and displacement were determined using the TrackMate plugin in Fiji to analyze LysoTracker-positive vesicles. Box plots represent pooled lysosome tracks from three independent biological replicates. Statistical significance was determined using a Kruskal-Wallis test. **P < 0.01, ****P < 0.0001. **(C)** Representative confocal microscopy images of mitochondria-lysosome contact sites detected by proximity ligation assay (PLA) using TOMM20 and LAMP1 antibodies in shNT-, shPLA2G15-1-, or shPLA2G15-2-transduced Huh7.5 cells. Nuclei were stained with DAPI (blue). Scale bars, 10 μm. **(D)** Quantification of TOMM20-LAMP1 PLA signals shown in panel C. PLA puncta were quantified on a per-cell basis. Statistical significance was determined using a Kruskal-Wallis test. ****P < 0.0001.

To determine whether these alterations correlated with alterations in mitochondria-lysosome interactions, we performed a LAMP1-TOMM20 proximity ligation assay in PLA2G15-depleted cells. Similar to the phenotype observed during flavivirus infection, PLA2G15 depletion resulted in a significant reduction in mitochondria-lysosome contact sites (Fig. 4C, D), with a decrease in the median number of PLA puncta per cell by approximately 60% and 50% in shPLA2G15-1 and shPLA2G15-2 conditions, respectively. Importantly, this decrease was not attributable to impaired lysosomal biogenesis, as depletion of PLA2G15 did not reduce the expression of lysosomal markers or lysosomal biogenesis-associated genes (Supplementary Fig. 4B). Overall, these results demonstrate an unreported role for PLA2G15 in lysosomal dynamics and interactions with mitochondria with impacts on their morphology.

### DENV and ZIKV infections induce BMP accumulation at viral replication compartments

Having established PLA2G15 as a host dependency factor for DENV and ZIKV replication and a regulator of BMP homeostasis, we next investigated whether BMP metabolism is altered during flavivirus infection. We quantified BMP global levels in DENV-2- and ZIKV-infected Huh7.5 cells at 48 hpi by confocal microscopy using BMP-specific antibodies. Quantification of BMP signal intensity revealed a significant increase in BMP abundance in DENV-2-infected cells relative to mock-infected controls, whereas ZIKV-infected cells exhibited a similar trend toward increased BMP levels close to significance (p-adjusted value = 0.0672) (Fig. 5A, B). These findings indicate that flavivirus infection promotes BMP accumulation and suggest that remodeling of BMP homeostasis may contribute to the viral life cycle. Moreover, co-staining of NS3 and BMPs revealed a pronounced accumulation of BMPs within NS3-enriched regions in both DENV-2- and ZIKV-infected cells (Fig. 5C). Overall, these findings support that flaviviruses co-opt the metabolism of specific BMP species and a potential role for BMP-enriched membranes in flavivirus replication.

**Figure 5.**
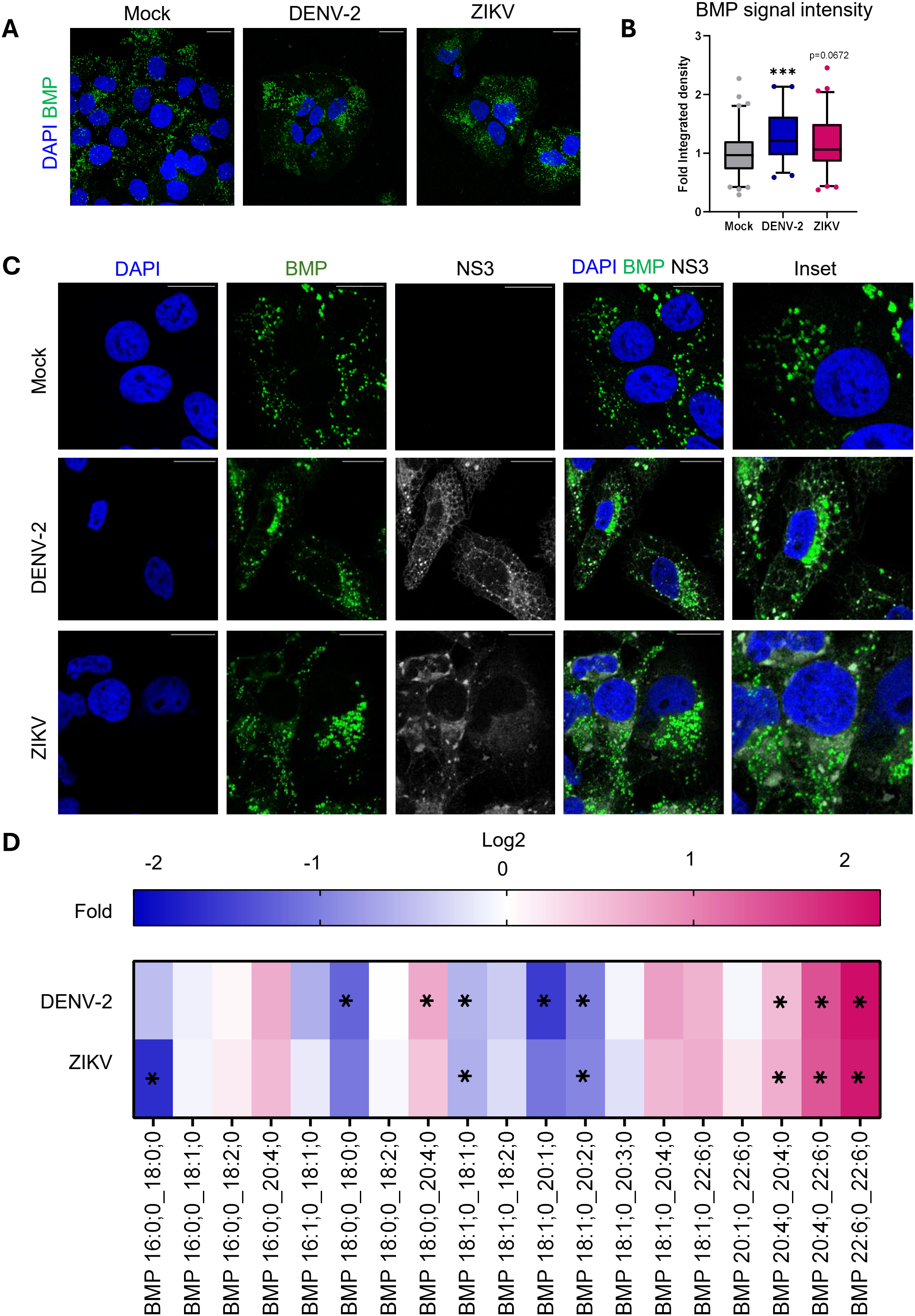
DENV-2 and ZIKV infection promote BMP accumulation at viral replication compartments. **(A)** Representative confocal microscopy images of BMP staining (green) in mock-, DENV-2-, or ZIKV-infected Huh7.5 cells. Nuclei were stained with DAPI (blue). Scale bars, 20 μm. **(B)** Quantification of BMP signal intensity in mock-, DENV-2-, or ZIKV-infected cells. BMP signal was measured as integrated density and normalized to the mock-infected condition. A minimum of 50 cells per condition were quantified across three independent biological replicates. Statistical significance was determined using a Kruskal-Wallis test. ***P < 0.001. **(C)** Representative confocal microscopy images showing BMP staining (green) and NS3 immunostaining (gray) in mock-, DENV-2-, or ZIKV-infected Huh7.5 cells. Nuclei were stained with DAPI (blue). Merged images and magnified insets highlighting BMP accumulation at NS3-positive structures are shown on the right. Scale bars, 20 μm. **(D)** Heatmap showing changes in individual BMP species following DENV-2 or ZIKV infection. Values are expressed as fold change relative to mock-infected cells. Statistical significance was determined using a Kruskal-Wallis test. *P < 0.05.

To test whether this increase in BMP abundance during flavivirus infection reflects the accumulation of specific BMP subspecies or a broader remodeling of the BMP lipidome, we performed targeted lipidomic analysis in DENV-2- and ZIKV-infected cells at 48 hpi. In contrast to PLA2G15 depletion, which resulted in the accumulation of BMP species spanning a wide range of acyl-chain compositions (Fig. 3I; Supplementary Fig. 4A), flavivirus infection resulted in a preferential enrichment of BMP species containing long and polyunsaturated fatty acyl chains (Fig. 5D, Supplementary Fig 6A). Notably, the strongest increases were observed for BMP species containing arachidonoyl (C20:4) and docosahexaenoyl (C22:6) chains. This specific accumulation of long-chain BMP species correlated with an increase (yet non-significant) in the abundance of the fatty acids used for their synthesis (*i.e.*, arachidonic acid and docosahexaenoic acid) were in infected cells as measured by GC-MS in parallel with the same samples (Supplementary Fig. 6B, C). In contrast, BMPs containing only C18 chains (i.e., oleoyl (C18:1) or octadecanoyl (C18:0) chains) were reduced upon infection (Fig. 5D, Supplementary Fig 6A). Taken together, these results indicate that viral infection promotes a selective remodeling of the BMP lipidome rather than a global increase in all BMP species.

### The flaviviral protease NS3 targets PLA2G15 in a proviral manner

Given that PLA2G15 depletion recapitulated several of the lysosomal phenotypes observed during DENV-2 and ZIKV infection, we hypothesized that flaviviruses may modulate PLA2G15 expression during infection. To investigate this possibility, we monitored PLA2G15 expression over the course of infection at the protein and mRNA levels. At 24 hpi, PLA2G15 expression was not significantly changed (Supplementary Fig. 7A-B). In contrast, at 48 h post-infection, PLA2G15 protein abundance in DENV-2 and ZIKV-infected Huh7.5 cells was reduced by 68% and 43%, respectively while *PLA2G15* mRNA levels increased by 2.1-fold and 1.3-fold, respectively (Fig. 6A, B). Consistently, the levels of ectopically expressed HA-tagged PLA2G15-HA were also decreased upon infection with both viruses (Fig. 6C). Interestingly, DENV-2 infection resulted in the appearance of an additional lower-molecular-weight PLA2G15 species, which was not detected in ZIKV-infected cells (Fig. 6C), suggesting a distinct mechanism of PLA2G15 regulation for these two flaviviruses.

**Figure 6.**
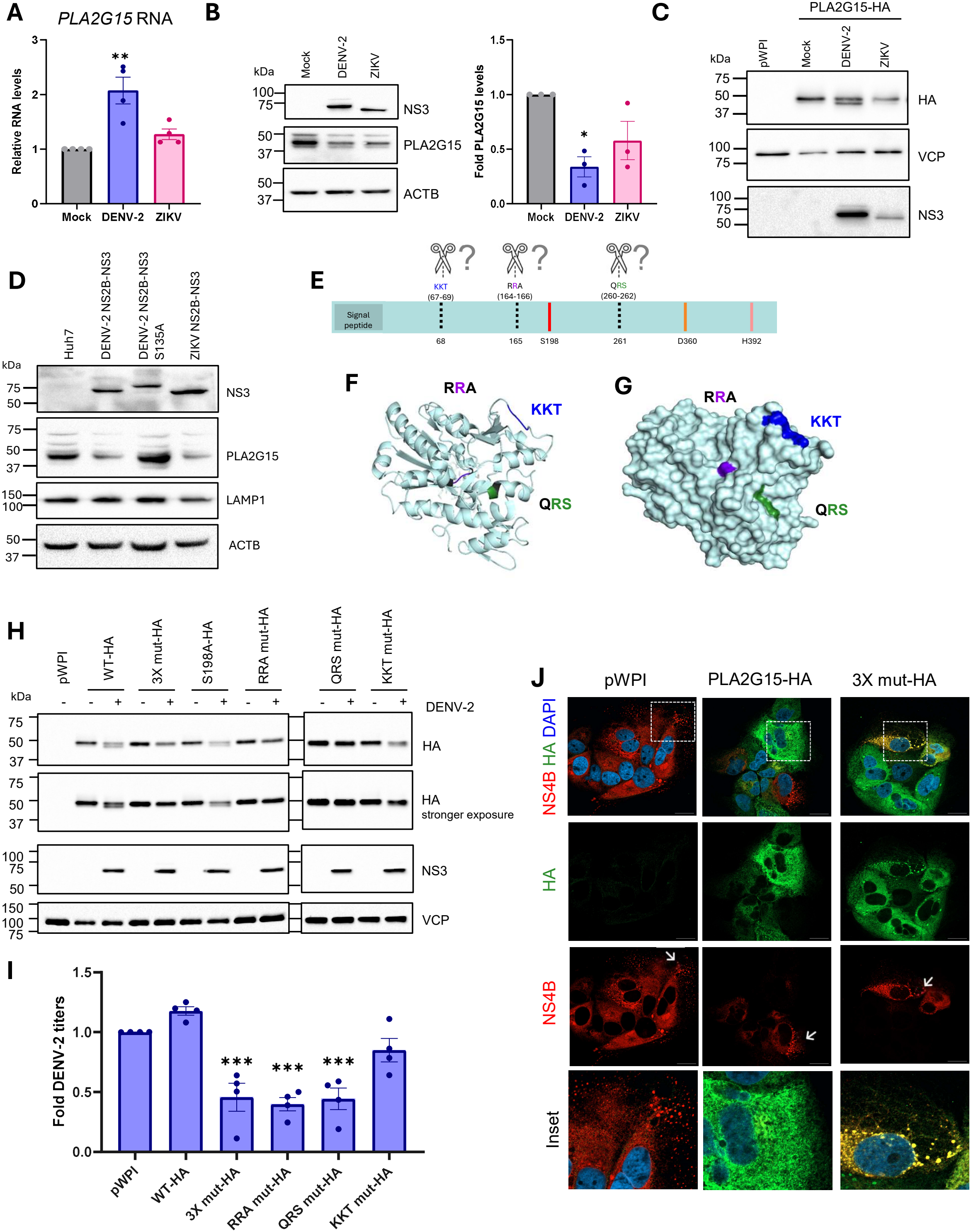
NS2B3-mediated cleavage of PLA2G15 promotes DENV-2 and ZIKV replication. **(A)** RT-qPCR quantification of PLA2G15 mRNA levels in mock-, DENV-2-, or ZIKV-infected Huh7.5 cells. Gene expression was normalized to HPRT and expressed relative to mock-infected cells. Data are presented as mean ± SEM from four independent biological replicates. Statistical significance was determined using a Kruskal-Wallis test. **P < 0.01. **(B)** Immunoblot analysis of PLA2G15 protein abundance in mock-, DENV-2-, or ZIKV-infected Huh7.5 cells. NS3 was used to confirm viral infection, and ACTB served as a loading control. Quantification of PLA2G15 protein levels is shown on the right. PLA2G15 abundance was normalized to ACTB and expressed relative to mock-infected cells. Data are presented as mean ± SEM from three independent biological replicates. Statistical significance was determined using a Kruskal-Wallis test. *P < 0.05. **(C)** Immunoblot analysis of Huh7.5 cells expressing PLA2G15-HA following mock, DENV-2, or ZIKV infection. HA immunoblotting was used to monitor PLA2G15-HA abundance. NS3 was used to confirm viral infection, and VCP served as a loading control. **(D)** Immunoblot analysis of Huh7 cells stably expressing DENV-2 NS2B3, ZIKV NS2B3, or the catalytically inactive DENV-2 NS2B3 S135A mutant. PLA2G15 and LAMP1 protein abundance were assessed by immunoblotting. NS3 immunoblotting confirmed NS2B3 expression, and ACTB served as a loading control. **(E)** Schematic representation of PLA2G15 showing the predicted NS2B3 cleavage motifs KKT, RRA, and QRS, as well as the catalytic triad residues S198, D360, and H392. **(F, G)** Structural ribbon (G) and surface (H) representations of PLA2G15 showing the location of the predicted NS2B3 cleavage motifs KKT, RRA, and QRS. **(H)** Immunoblot analysis of Huh7.5 cells expressing the empty vector pWPI, wild-type PLA2G15-HA, or the indicated PLA2G15 cleavage-site mutants following mock infection or DENV-2 infection. HA, NS3, and VCP were detected by immunoblotting. NS3 was used to confirm viral infection, and VCP served as a loading control. **(I)** Effect of PLA2G15 cleavage-site mutants on DENV-2 replication. Huh7.5 cells expressing the empty vector pWPI, wild-type PLA2G15-HA, or the indicated PLA2G15 cleavage-site mutants were infected with DENV-2 at an MOI of 0.01 or 0.05. Viral replication was quantified by plaque assay and expressed relative to pWPI-transduced cells. Data are presented as mean ± SEM from four independent biological replicates. Statistical significance was determined using a one-way ANOVA. *P < 0.05, ***P < 0.001. **(J)** Representative confocal microscopy images of Huh7.5 cells expressing the empty vector pWPI, PLA2G15-HA, or the cleavage-resistant PLA2G15 3X mut-HA construct. Cells were infected with DENV-2 and immunostained for HA (green) and NS4B (red). Nuclei were stained with DAPI (blue). Insets show magnified regions of interest. Scale bars, 20 μm.

We next investigated whether the reduction in PLA2G15 abundance could be explained by degradation through cellular protein degradation pathways. Pharmacological inhibition of lysosomal degradation with bafilomycin A1 or proteasomal degradation with epoxomicin failed to restore PLA2G15 levels during DENV-2 or ZIKV infection (Supplementary Fig. 7C-D), indicating that neither pathway is primarily responsible for PLA2G15 downregulation. We therefore hypothesized that the flaviviral NS3 protease directly targets PLA2G15.To test this hypothesis, we evaluated PLA2G15 abundance in Huh7 cells stably expressing DENV-2 NS2-NS3 precursor (NS2B being the co-factor of the protease), ZIKV NS2B-NS3, or the catalytically inactive DENV-2 NS2B-NS3 S135A mutant. Expression of either DENV-2 or ZIKV protease complex resulted in a marked reduction in PLA2G15 levels (40% and 50% reductions for DENV- and ZIKV-NS2B3, respectively), whereas the catalytically inactive S135A mutant failed to induce PLA2G15 downregulation (Fig. 6D). Of note, this mutant did exhibit a higher molecular weight, because it was unable to achieve its protease-mediated maturation via the cleavage of the N2B-NS3 junction. These findings indicate that DENV and ZIKV protease activity downregulates PLA2G15 expression, further suggesting a direct cleavage of this host factor.

To identify potential NS3 targeting sites within PLA2G15, we examined the PLA2G15 amino acid sequence for motifs corresponding to the reported DENV and ZIKV NS3 consensus cleavage sequences (Voss *et al*, 2024). This analysis identified three putative cleavage motifs, hereafter referred to as KKT, RRA, and QRS sites (based on the potential P2, P1, and P1’ positions), which were selected for further investigation (Fig. 6E). Structural analysis revealed that all three putative cleavage motifs were mostly at the surface of PLA2G15 and theoretically exposed for NS3 cleavage (Fig. 6F, G). The KKT motif appeared fully exposed, whereas only the central arginine residue (P1 position) of the RRA motif was accessible at the protein surface. Similarly, within the QRS motif, the arginine (P1) and serine (P1’) residues were surface-exposed, while the glutamine residue appeared buried within the protein structure.

To investigate the NS3 targeting of PLA2G15 potentially through these predicted motifs, we generated a series of cleavage-resistant mutants of PLA2G15-HA. The residues at the P2 and P1 positions immediately upstream of each predicted cleavage site were substituted with alanines, generating three individual mutants: KKT mut (KKT → AAT), RRA mut (RRA → AAA), and QRS mut (QRS → AAS). In addition, a 3X mut PLA2G15-HA was engineered by combining all three mutations. These mutants, together with the catalytically inactive S198A mutant, were expressed in Huh7.5 cells via lentiviral transduction.

PLA2G15-HA-transduced cells were subsequently infected with DENV-2 or ZIKV to assess the impact of infection on PLA2G15 abundance (Supplementary Fig. 7E). In DENV-2-infected cells, the 3X mut, RRA mut, and QRS mut constructs displayed increased PLA2G15 abundance relative to wild-type PLA2G15-HA, indicating partial protection from virus-induced downregulation. In addition, the lower-molecular-weight PLA2G15 species observed in DENV-2-infected cells expressing wild-type PLA2G15-HA was no longer detected in cells expressing the 3X mut-HA, RRA mut-HA, or QRS mut-HA (Supplementary Fig. 7E, Fig. 6H). In contrast, this lower molecular weight product was still detected in the case of KKT mut-HA or the S198A catalytically dead mutant. This demonstrates the importance of the RRA and QRS motifs in NS3 targeting of PLA2G15 independently of its catalytic activity. Interestingly, none of the mutations restored PLA2G15 abundance during ZIKV infection (Supplementary Fig. 7E), indicating that the predicted KKT, RRA, and QRS motifs are not involved in ZIKV-mediated PLA2G15 targeting, which likely involves another molecular mechanism and/or PLA2G15 motif. As a control, the quantitative analysis of BMP staining in uninfected cells confirmed that the NS3-resistant mutants remained functionally active in decreasing BMP abundance relative to control cells, as did wild-type PLA2G15, whereas the catalytically inactive S198A PLA2G15 mutant failed to do so (Supplementary Fig. 8A, B).

To determine the functional significance of NS2B3-mediated PLA2G15 targeting, we quantified DENV-2 replication in Huh 7.5 cells overexpressing wild-type PLA2G15 or the above-mentioned mutants. Expression of wild-type PLA2G15-HA had marginal stimulatory impact on viral titers. In stark contrast, the expression of the DENV-resistant 3X mut, RRA mut, and QRS mut PLA2G15-HA mutants significantly reduced DENV-2 replication (Fig. 6I). Interestingly, the KKT mut construct failed to impair viral replication, consistent with its inability to prevent DENV infection-induced PLA2G15 processing. Consistent with the fact that these mutants were still targeted by ZIKV, their overexpression failed to impair ZIKV replication in contrast to that of DENV (Supplementary Fig. 7Gg). Overall, these data strongly support a relationship between the antiviral activity of the mutants and their capacity to resist DENV-mediated expression impairment. This observation supports the conclusion that the identified motifs are specifically involved in DENV-mediated regulation of PLA2G15 and are insufficient to account for PLA2G15 processing during ZIKV infection.

To gain more insight into the targeting of PLA2G15 by DENV, we analyzed the localization of the resistant mutants in DENV-2-infected cells. Strikingly, in contrast to wild-type PLA2G15-HA whose expression was decreased and remained dispersed in the cytoplasm, the DENV-resistant mutants were readily detectable (in line with the immunoblot data of Fig. 6H), and accumulated within large NS4B-containing structures (Fig. 6J, Supplementary Fig. 7F). These ultrastructures were previously demonstrated to be ER-derived convoluted membranes using CLEM and to be highly enriched in NS3 (Chatel-Chaix *et al*., 2016; Chatel-Chaix *et al*, 2015; Welsch *et al*., 2009) (Fig. 6J, Supplementary Fig. 7F). These results suggest that PLA2G15 transits via convoluted membranes where it is most likely targeted by NS3 and thus accumulates when the NS2B3 targeting motifs are disrupted. Together, these findings establish PLA2G15 as a functional target of the DENV-2 NS3 protease and indicate that PLA2G15 targeting constitutes a proviral mechanism that facilitates efficient viral replication.

### Amiodarone, a PLA2G15 inhibitor, inhibits flavivirus replication *in vitro* and reduces ZIKV brain burden *in vivo*

Considering that PLA2G15 knockdown inhibited both DENV-2 and ZIKV replication, we tested the antiviral activity of amiodarone, a clinically used antiarrhythmic drug and known inhibitor of PLA2G15 catalytic activity that acts as a cationic amphiphilic compound, preferentially accumulating within acidic lysosomal compartments where it perturbs lysosomal lipid metabolism and function (Hinkovska-Galcheva *et al*, 2021), in DENV-2- and ZIKV-infected Huh7.5 cells. Treatment with amiodarone significantly reduced both viral particle production and viral RNA levels for DENV-2 and ZIKV (Fig. 7A-D) at concentrations that did not induce detectable cytotoxicity (Fig. 7E). This supports the notion that PLA2G15 enzymatic activity contributes to efficient flavivirus replication.

**Figure 7.**
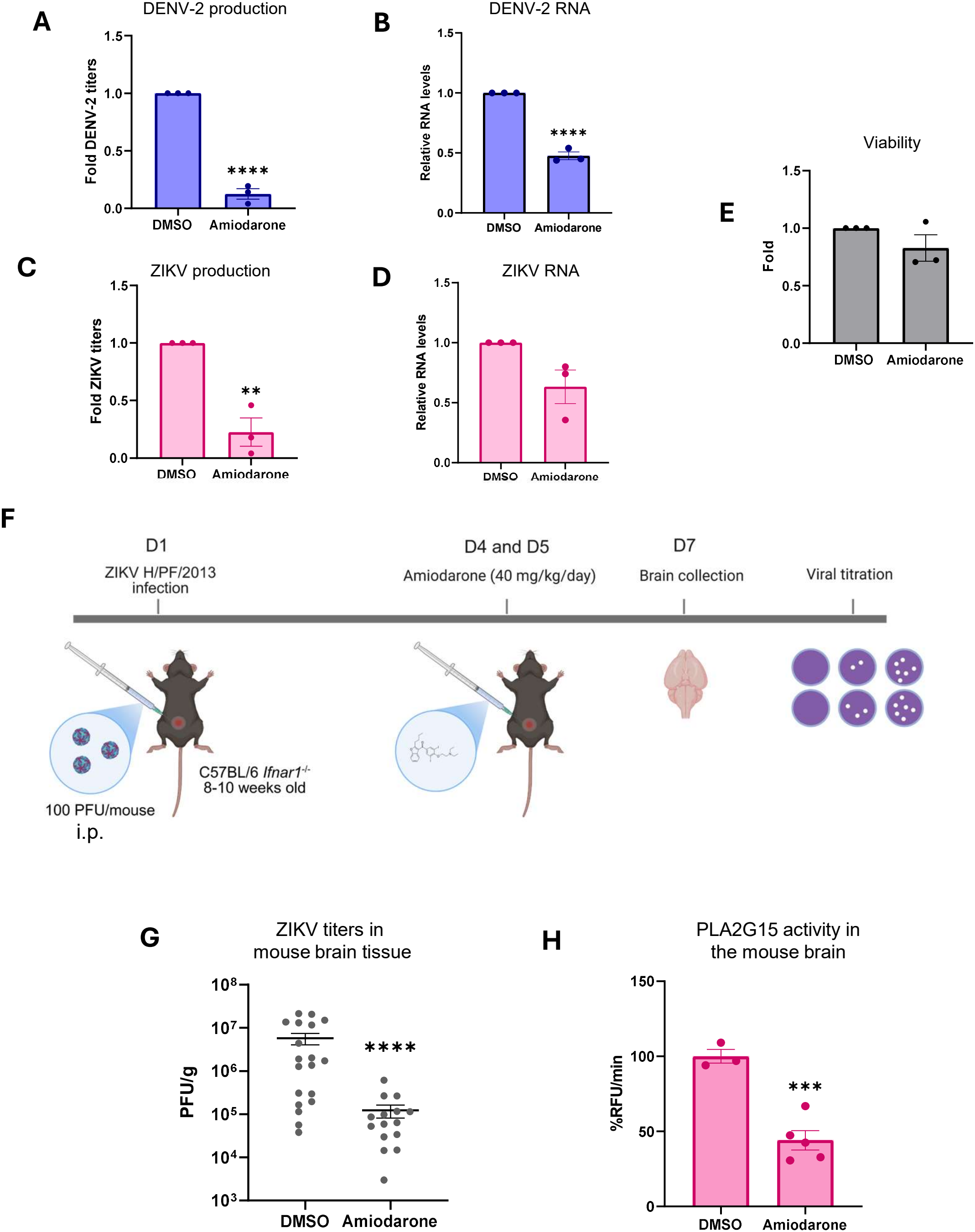
Amiodarone, a PLA2G15 inhibitor, reduces flavivirus replication in vitro and ZIKV brain burden in vivo. **(A, C)** Effect of amiodarone treatment on DENV-2 (A) and ZIKV (C) replication in Huh7.5 cells. Cells were infected with DENV-2 or ZIKV at an MOI of 0.05 and treated with 12.5 μM amiodarone hydrochloride or DMSO 2 h post-infection. Infectious viral particle production was quantified by plaque assay and expressed relative to DMSO-treated cells. Data are presented as mean ± SEM from three independent biological replicates. Statistical significance was determined using an unpaired Student’s t-test. **P < 0.01, ****P < 0.0001. **(B, D)** RT-qPCR quantification of DENV-2 (B) and ZIKV (D) RNA levels following amiodarone treatment. Experimental conditions were identical to those described in panels A and C. Viral RNA levels were normalized to HPRT and expressed relative to DMSO-treated cells. Data are presented as mean ± SEM from three independent biological replicates. Statistical significance was determined using an unpaired Student’s t-test. ****P < 0.0001. **(E)** Cell viability following treatment with 12.5 μM amiodarone hydrochloride or DMSO. Cell viability was determined using an MTT assay and expressed relative to DMSO-treated cells. Data are presented as mean ± SEM from three independent biological replicates. **(F)** Schematic representation of the *in vivo* amiodarone treatment protocol. *Ifnar1*^−/−^ mice were infected with ZIKV H/PF/2013 and treated with amiodarone (40 mg/kg/day) on days 4 and 5 post-infection. Brain tissues were collected on day 7 post-infection for viral titration and PLA2G15 activity measurements. **(G)** Quantification of infectious ZIKV particles in brain tissue collected from DMSO- or amiodarone-treated mice. Viral titers were determined by plaque assay and expressed as PFU/g of tissue. Each dot represents an individual mouse. Statistical significance was determined using a two-tailed Mann-Whitney test. ****P < 0.0001. **(H)** PLA2G15 enzymatic activity in brain tissue from DMSO- or amiodarone-treated mice. PLA2G15 activity was measured using a fluorometric assay and normalized to total protein content. Data are presented as mean ± SEM. Statistical significance was determined using an unpaired Student’s t-test. ***P < 0.001.

Given this antiviral activity observed in cell culture, we next investigated whether pharmacological inhibition of PLA2G15 could also limit flavivirus infection *in vivo*. C57BL/6 *Ifnar1*^-/-^ mice were intraperitoneally infected with ZIKV H/PF/2013 and treated with amiodarone at 4 and 5 days post-infection (Fig. 7F). Brains were collected two days later and analyzed for their content of ZIKV using plaque assays. We chose to start the treatment at day 4 because this is the earliest time at which ZIKV infectious particles are detectable in the brain in this model (unpublished data). Remarkably, amiodarone treatment resulted in a significant reduction in the median infectious viral titers by approximately 60% in the collected brain tissue compared to vehicle-treated animals (Fig. 7G). Consistent with a specific target engagement, PLA2G15 enzymatic activity was significantly reduced in the brains of amiodarone-treated mice (Fig. 7H). Together, these findings demonstrate that pharmacological targeting of PLA2G15 exerts antiviral activity against both DENV-2 and ZIKV *in vitro* and reduces viral burden in a ZIKV mouse model, highlighting PLA2G15 as a potential host antiviral target.

## DISCUSSION

Considering the reported impacts of flavivirus infections on mitochondrial morphodynamics and function, we characterized, in the present study, the proteome of immunopurified intact mitochondria isolated from control, DENV-infected, and ZIKV-infected cells. Using this dataset, we have already reported changes in the stoichiometry of proteins involved in the electron transport chain, such as COX7A/COX6C of complex IV and the C and D subunits of succinate dehydrogenase (complex II), the latter of which is also a key enzyme of the TCA cycle (Freppel *et al*., 2025). This phenotype accounts for the alterations in the respiratory activity of infected cells reported by several groups, including ours (Barbier *et al*., 2017; Fontaine *et al*, 2015). A more extensive analysis of these omics data revealed additional changes in pulled-down protein stoichiometry beyond the respiratory pathway, including proteins localized in non-mitochondrial organelles. Indeed, this procedure under native conditions unsurprisingly resulted in the co-isolation of heterotypic organelles normally interacting with mitochondria, such as the ER. Notably, the modulated hits were significantly enriched in lysosomal components. Subsequent microscopy-based evaluation revealed that DENV and ZIKV infection reduces the physical contacts between lysosomes and mitochondria. This correlated with an accumulation of lysosomes in the replication compartment as well as impairment in their motility (Fig. 2). Being highly dynamic and transient, mitochondria-lysosome contact sites (MLCS) have been reported to mark mitochondrial fission sites (Wong *et al*., 2018). The coordination between this heterotypic organelle association and mitochondrial fragmentation is presumably achieved through the functional association between lysosomal GTP-coupled Rab7 and TBC1D15 with the mitochondrial fission factor DRP1 phosphorylated on Ser 616 (Gu *et al*, 2022; Pan *et al*, 2020; Sun *et al*, 2022). Most interestingly, DENV- and ZIKV-infected cells exhibit an elongated mitochondrial network due to the inhibition of DRP1 phosphorylation at this residue (Barbier *et al*., 2017; Chatel-Chaix *et al*., 2016). which is therefore expected to impair MLCSs. Furthermore, ER-mitochondria contact sites (ERMCs), which also contribute to mitochondrial fission, are also disrupted in infected cells (Chatel-Chaix *et al*., 2016; Freppel *et al*., 2025). Thus, considering that tripartite ER-mitochondria-lysosome interactions exist and contribute to the regulation of mitochondrial morphodynamics (Boutry & Kim, 2021), it is tempting to speculate that the concomitant loss of ERMCs and MLCSs contributes to the mitochondrial elongation observed in DENV- and ZIKV-infected cells.

More generally, the endogenous functions of MLCs remain poorly understood, as these contact sites have only recently been identified. They have been implicated in the exchange of calcium, iron, and cholesterol between the two organelles (Rizzollo & Agostinis, 2025). It will therefore be important to determine whether flavivirus-induced disruption of MLCs affects these processes. Interestingly, MLC dysfunction has been linked to several neurological disorders, including Niemann-Pick and Batten diseases, raising the hypothesis about a potential involvement of MLCS in ZIKV pathogenesis in the central nervous system. Noteworthily, HBV replication was shown to decrease colocalization between lysosomes and mitochondria, and the RNAi-mediated impairment of MLCS increased viral replication (Wei *et al*, 2025). This underscores that the viral targeting of MLCS might be conserved to some extent as a strategy used by several pathogens to maximize their replication.

Following our phenotypic RNAi screen targeting candidate proteins identified in the mitoproteome analysis, we identified PLA2G15 as a host factor that positively regulates DENV and ZIKV replication (Fig.3A-F). PLA2G15 is a lysosome-specific A2 phospholipase (Shayman & Tesmer, 2019). While its exact role in BMP metabolism was long debated when we initiated this study, recent reports established PLA2G15 as a BMP hydrolase responsible for the catabolism of this lipid species (Nyame *et al*., 2025). Consistent with these findings, our lipidomic and imaging analyses revealed that PLA2G15 depletion resulted in increased cellular BMP abundance (Fig. 3G-I). PLA2G15 enzymatic activity appears to be required for viral replication since amiodarone treatment reduced virus yields both in cell culture and in the brain of ZIKV-infected *Ifnar*^-/-^ mice (Fig. 7). Importantly, our results underscore new unreported functions of PLA2G15 in mitochondrial morphodynamics and interorganelle interactions since PLA2G15 knocked-down cells did exhibit altered MLCS and fragmented mitochondria without any change in the respiratory metabolism (Fig. 4C, D; Supplementary Figs. 3C-D, 5C). Considering that MLCS formation is normally associated with mitochondrial fission (Wong *et al*., 2018), it was surprising to observe these two phenotypes, further suggesting two independent roles of PLA2G15. While the proviral role of PLA2G15 was confirmed in multiple cell lines, our extensive characterization was performed in the Huh7.5 liver cell line, which harbors a defect in RIG-I-dependent induction of type I interferon responses. Furthermore, our unpublished data support that the decrease in flavivirus replication observed upon PLA2G15 knockdown is not associated with exacerbated virus-induced apoptosis. Thus, the observed PLA2G15-related phenotypes were not attributed to the activation of innate immune responses or cell death upon infection. Most interestingly, PLA2G15 levels were decreased in either infected or NS2B/3-overexpressing cells in a protease activity-dependent manner (Fig. 6A-D). Notably, such a reduction was not observed at the *PLA2G15* mRNA level. Consistent with a post-transcriptional mechanism, the phenotype was recapitulated in PLA2G15-HA-overexpressing cells. Importantly, overexpressed PLA2G15-HA proteins mutated in predicted NS3 cleavage sites (but retaining their BMP metabolism activity): 1-were less sensitive to DENV infection-induced downregulation, 2- accumulated in convoluted membranes, known to be highly enriched in NS3, and 3- inhibited DENV replication. This strongly supports that NS3 directly targets PLA2G15 and that this is required for optimal replication. NS3 targeting of PLA2G15 is expected to occur co-translationally since PLA2G15 is translocated into the ER lumen during its synthesis before being trafficked to the lysosomes. Compatible with this mechanism of action, a recent report by Wong and colleagues showed that flaviviral NS3, through an interaction with SRP54, is able to co-opt the ER translocon machinery and rewire SRP-mediated translation (Wong *et al*, 2024). The inability of the 3X mut, RRA mut, and QRS mut PLA2G15 mutants to be impaired by NS3 is also reflected by their accumulation in CMs (Fig. 6J; Supplementary Fig. 7F), which are highly enriched in NS3. This was not observed with wild-type PLA2G15, especially considering its lower signal in infected cells and the difficulty of identifying double-positive cells. Remarkably, our engineered DENV-resistant PLA2G15 mutant remains sensitive to ZIKV infection-induced downregulation. While this underscores some DENV specificity to the phenotype, it also suggests that ZIKV NS3 may target alternative motifs within PLA2G15 or promote its downregulation through a distinct pathway. Given that both PLA2G15 depletion and expression of NS3-resistant PLA2G15 mutants impaired viral replication, this suggests that NS3-mediated cleavage of PLA2G15 may generate cleavage product(s) exhibiting proviral activity. However, such putative endogenous products would be highly unstable/transient since we were unable to detect any low molecular weight PLA2G15 in western blotting even upon treatment with epoxomicin, a proteasome inhibitor (Supplementary Fig. 7C). An alternative model would that PLA2G15 is required for the early steps of the life cycle and must be degraded later by NS3 because otherwise, its accumulation in CMs inhibits viral replication as seen when resistant mutants are expressed. This is consistent with the fact that PLA2G15 expression downregulation was observed only from 48 hours post-infection, *i.e.*, the peak of replication at which mitochondria elongate, ERMCs are impaired, and CMs become abundant in Huh7-derived cells, which is important to dampen virus-induced cell death and innate immune responses. Interestingly, it was reported that the pre-treatment of human endothelial cells with anti-BMP antibodies before DENV infection reduced and/or delayed viral replication (Pattanakitsakul *et al*, 2010). Furthermore, two studies showed that BMP-rich liposomes stimulate fusion with DENV virions in vitro (Carpio & Villalain, 2020; Zaitseva *et al*, 2010), while the DENV envelope (E) is predicted to bind BMP. This would imply that BMP metabolism influences entry and thus, prevents counterproductive superinfection at late time points of infection via NS3-mediated downregulation of PLA2G15 expression. Nevertheless, this BMP/E interplay remains to be confirmed in cell culture settings, and the temporal regulation of the flavivirus life cycle by PLA2G15 will have to be further characterized in future studies.

Our targeted lipidomic analyses revealed that both DENV and ZIKV infections substantially remodel the cellular BMP landscape. Although flavivirus-induced changes in global cellular lipid composition have been extensively documented (Elliott *et al*., 2023; Hehner *et al*., 2024; Leier *et al*., 2020; Mingo-Casas *et al*., 2023; Perera *et al*., 2012; Vial *et al*., 2020), the impact of flavivirus infection on individual BMP species has, to our knowledge, not been specifically investigated. Most specifically, our analysis revealed that the levels of BMP containing very long acyl chains such as those produced from the fatty acid docosahexaenoic acid (DHA; C22:6) were increased while those with shorter chains (e.g., oleic acid (OA); C18:1) were decreased (Fig. 5D; Supplementary Fig. 6A). This strongly suggests that DENV and ZIKV flaviviruses rewire BMP metabolism and co-opt specific BMP species. The impairment of PLA2G15 expression is expected to result in an increase in BMP levels and most likely account for the accumulation of very-long acyl chain BMPs. Consistently, the knockdown of pharmacological inhibition of HSD17B12, one of the enzymes responsible for the production of very-long chain fatty acids of fatty acids (and used for BMP synthesis), resulted in an impairment of both DENV and ZIKV replication (Mohamed *et al*, 2020). A more recent study by Hehner and colleagues showed that DENV relies on the elongation of fatty acids, although it is to be noted that this was not observed with other tested flaviviruses (including ZIKV (Hehner *et al*, 2025)). Overall, this supports the idea that the metabolism of very-long acyl chain-containing BMPs would be specifically targeted by flavivirus to increase their abundance in infected cells. However, such a model cannot explain why shorter acyl chain-containing BMP species (*e.g.*, with C18:1) were actually less abundant in infected cells according to our lipidomic data. This implies that these BMPs were not targeted by PLA2G15. Nyame and colleagues showed that BMP acylated at the sn2 and sn2’ positions of the glyceryl moieties and with an *S,S* stereochemical configuration are resistant to PLA2G15-mediated hydrolysis (Nyame *et al*., 2025). Although these chemical properties were not determined in our lipidomic data, it is tantalizing to speculate that in infected cells, PLA2G15 degrades only specific species of BMP, especially considering the possibility that it would be depleted from lysosome sub-populations with different BMP content. A valid hypothesis explaining the decrease in the levels of specific BMPs in infected cells could be that DENV and ZIKV also target the BMP synthesis pathway. CLN5 has been recently identified as an important BMP synthase (Medoh *et al*, 2023). Therefore, it will be interesting to evaluate whether modulating the activity of this host factor impacts flavivirus replication.

BMPs are known to influence several biological properties of membranes, such as organization and exchange of other lipids, membrane fluidity, membrane-protein associations and protein activity. Notably, BMP stimulates the export of cholesterol via direct interaction with the protein NPC2(McCauliff *et al*, 2019). Interestingly, DHA-containing BMP was shown to have a specialized role as an antioxidant since it is more prone to peroxidation compared to OA-rich BMP(Bouvier *et al*, 2009). It was proposed to constitute a “sacrificial antioxidant” to protect neighboring lipids (such as cholesterol) from oxidative stress. Since cholesterol is associated with viral replication complexes, convoluted membranes and virus assembly(Goellner *et al*, 2023; Mackenzie *et al*, 2007; Soto-Acosta *et al*, 2017). The observed accumulation of BMP in infected cells might reflect the high demands for ER membrane remodeling.

Importantly, BMP metabolism has been associated with several neurological diseases. For instance, Batten disease, an inherited neurodegenerative disorder, can be associated with inherited polymorphisms in CLN5, the BMP synthase, correlating with a depletion of BMPs(Medoh *et al*., 2023; Rawat *et al*, 2026). In the case of Niemann-Pick disease, associated with pathological polymorphisms in NPC proteins, cholesterol accumulates in lysosomes. Most strikingly, PLA2G15 invalidation (and associated increase in BMP levels) reverted the cholesterol defects related to NPC1 mutations in an in vivo Niemann-Pick disease model, resulting in an improvement in mouse survival. More generally, it was proposed to use the levels of BMPs (especially those with DHA) in extracellular body fluids as a biomarker of lysosomal storage disorders(Rabia *et al*, 2020).

Considering all this, it will be relevant to evaluate whether the alteration of BMP metabolism contributes to flavivirus pathogenesis *in vivo*, especially in the context of the neurodevelopmental syndrome caused by ZIKV infection of the fetal brain. Our data with amiodarone treatment *in vivo* suggest that the pharmacological inhibition of PLA2G15 may alleviate ZIKV burden in the brain and ultimately neuropathogenesis. This will have to be assessed in in utero ZIKV infection models using PLA2G15 knock-out or treatment with a highly specific inhibitor, which is not yet available despite being clinically developed for treating lysosomal storage disorders. If such a drug is effective and shows antiviral activity, targeting the BMP pathway might constitute a promising therapeutic approach against flavivirus infections, for which no treatments are approved so far.

## METHODS

### Cell lines and culture conditions

Huh7.5 cells, Huh7 cells (Elabscience Biotechnology, #EP-CL-0120), A549 cells (ATCC, #CCL-185), VeroE6 cells (ATCC, #CRL-1586), HeLa cells, HEK293T cells, and normal human astrocyte (NHA) ere maintained in Dulbecco’s Modified Eagle Medium (DMEM; Life Technologies) supplemented with 10% fetal bovine serum (FBS; Wisent), 1% non-essential amino acids (Life Technologies), and 1% penicillin-streptomycin (Life Technologies). Cells were cultured at 37 °C in a humidified atmosphere containing 5% CO_2_. Huh7.5, HeLa, HEK293T and NHA cells were kindly provided by Dr. Patrick Labonté (Institut National de la Recherche Scientifique, Canada) and Dr. Frédérick-Antoine Mallette (Université de Montréal, Canada).

### Viruses

ZIKV H/PF/2013 (Asian lineage; EVAg, catalog number 001V-EVA1545) and ZIKV MR766 (African lineage; EVAg, catalog number 001V-EVA143) were obtained through the European Virus Archive Global (EVAg) and amplified in Vero E6 cells as described before (Freppel *et al*, 2018). Supernatants were harvested at 4, 5, 6, and 7 days post-infection, clarified by filtration at 0.455 µm, supplemented with HEPES to a final concentration of 10 mM, and stored at −80°C until use. The stocks of DENV-2 (strain 16681s), as well as DENV-R2A (strain 16681s) and ZIKV-R2A (strain FSS13025) reporter viruses were produced with plasmid-based reverse genetics systems (kind gifts from Dr. Ralf Barthenschlager (University of Heidelberg, Germany)(Fischl & Bartenschlager, 2013), and Pei-Yong Shi (University of Texas Medical Branch, USA)(Shan *et al*, 2016) exactly as described before(Chatel-Chaix *et al*., 2015; Sow *et al*, 2023). Briefly, these plasmids were linearized and submitted to in vitro transcription using T7 or SP6 polymerase with the mMESSAGE mMACHINE SP6 or T7 Transcription kits (Thermo-Fisher). The resulting viral genomic RNA was electroporated into Vero E6. Virus-containing cell supernatants were collected, and viral titers were determined using plaque assays, exactly as we have described before in detail (Anton *et al*., 2021; Freppel *et al*., 2025; Freppel *et al*., 2018; Mazeaud *et al*, 2021; Mazeaud *et al*, 2024; Sow *et al*, 2024). DENV-2 was subsequently amplified in Vero E6 cells following an infection at a multiplicity of infection (MOI) of 0.001.

### Plasmids and mutagenesis

The coding sequences of wild-type PLA2G15, PLA2G15 S198A, KKT mut (KKT→ AAT), RRA mut (RRA → AAA), QRS mut (QRS → AAS), and 3X mut were synthesized (Thermo Fisher Scientific). To preserve the N-terminal signal peptide of PLA2G15, a hemagglutinin (HA) epitope tag was fused to the C-terminus of each construct with a four-glycine linker. All constructs were cloned into the AscI-SpeI cassette of the lentiviral vector pWPI and used to generate lentiviral particles for stable transgene expression experiments.

### Lentiviral transduction, shRNA-mediated knockdown and transgene expression

Gene silencing was achieved using transduction with lentiviruses generated with pLKO plasmids expressing MISSION shRNAs (MilliporeSigma). The following shRNAs (encodetargeting PLA2G15 were used: shPLA2G15-1 (TRCN0000372890) and shPLA2G15-2 (TRCN0000372891). shDRP1 and shMFN2 constructs were described elsewhere (Chatel-Chaix *et al*., 2016). Lentiviral particles were produced in HEK293T cells by co-transfection of pLKO-shRNA or pWPI expression constructs with the packaging plasmids pCMV-Gag-Pol and pMD2-VSV-G using 25-kDa linear polyethylenimine (Polysciences Inc.), as previously described (Anton *et al*., 2021; Chatel-Chaix *et al*., 2016; Mazeaud *et al*., 2021). Forty-eight hours post-transfection, lentivirus-containing supernatants were collected, filtered, and stored at −80°C until use. Lentivirus titration was performed in HeLa cells, as previously described (Freppel *et al*., 2025). Huh7.5 cells were transduced with lentiviral particles at a MOI of 5-10 in the presence of 8 μg/mL polybrene.

### RNA extraction and RT-qPCR

Total RNA was extracted using the RNeasy Mini Kit (Qiagen) according to the manufacturer’s instructions. cDNA was synthesized using the QuantiTect Reverse Transcription Kit (Qiagen). Quantitative PCR was performed using a 1:100 dilution of cDNA and the SYBR Green Master Mix (Applied Biosystems) with a CFX96 Real-Time PCR Detection System (Bio-Rad) or a LightCycler 96 (Roche). Relative gene expression was calculated using the ΔΔCt method and normalized to *HPRT* mRNA expression. Primer sequences are provided in Supplementary Table 4.

### Mitochondrial isolation

Mitochondrial isolation was carried out exactly as previously described (Freppel *et al*., 2025). Huh7.5 cells were infected with DENV-2 16681s (MOI 2), ZIKV H/PF/2013 (MOI 10), or ZIKV MR766 (MOI 2). Forty-eight hours post-infection, cells were harvested, washed twice with PBS, and counted prior to mitochondrial isolation. Mitochondria were isolated from 1 × 10^7^ cells using the Mitochondria Isolation Kit for Human Cultured Cells (Miltenyi Biotec) according to the manufacturer’s instructions. Briefly, cells were lysed in ice-cold lysis buffer supplemented with protease inhibitors, and mitochondrial fractions were purified by anti-TOMM22 magnetic affinity separation. An aliquot of the cell lysate was collected before magnetic labeling and retained as the total cell lysate fraction. For validation experiments, mitochondrial isolation was performed following the same protocol, and samples were analyzed by immunoblotting.

### Label-free proteomic analysis

The preparation and processing of the samples from control and infected cells for label-free proteomic analysis were done exactly as previously reported (Freppel *et al*., 2025). Isolated mitochondria were pelleted by centrifugation at 13,000 × g for 2 min at 4°C and resuspended in 40 μL of U/T buffer (6 M urea, 2 M thiourea, 10 mM HEPES, pH 8.0). Protein reduction and alkylation were performed using 10 mM DTT and 55 mM iodoacetamide, respectively, in 50 mM ammonium bicarbonate (ABC) buffer (50 mM NH₄HCO₃, pH 8.0). For whole-proteome analysis, 5 × 10⁶ washed cells were lysed in a buffer containing 6 M guanidine chloride, 10 mM tris(2-carboxyethyl)phosphine (TCEP), and 0.1 M Tris-HCl (pH 8.0). Fifty micrograms of clarified protein lysates were reduced and alkylated, and peptides were purified on StageTips as described above. Following digestion with 1 μg LysC (WAKO Chemicals USA) for 3 h at room temperature, samples were diluted in ABC buffer and further digested overnight at room temperature with trypsin (Promega). Peptides were purified using self-assembled StageTips containing three C18 Empore filter discs (3M) and analyzed by liquid chromatography coupled to mass spectrometry on a Q Exactive HF instrument (Thermo Fisher Scientific), as previously described (Scaturro *et al*, 2018).

Raw mass spectrometry data were processed using MaxQuant (version 1.5.6.2) and the integrated Andromeda search engine. Spectra were searched against the *Homo sapiens* UniProtKB proteome database (UP000005640; release 2012_02), containing forward and reverse sequences, supplemented with DENV (UniProtKB: P29990) and ZIKV (UniProtKB: KU955593) protein sequences. Label-free quantification (LFQ) was performed using the LFQ algorithm implemented in MaxQuant, as previously described (Holze *et al*, 2018; Tyanova *et al*, 2016a).

Additionally, intensity-based absolute quantification (iBAQ) and the “Match Between Runs” feature were enabled. Carbamidomethylation was specified as a fixed modification, whereas methionine oxidation and protein N-terminal acetylation were included as variable modifications. Search parameters included an initial precursor mass tolerance of 6 ppm and a fragment ion mass tolerance of 0.5 Da. Peptide and protein identifications were filtered using an FDR threshold of 0.01.

Downstream analysis was performed using Perseus (version 1.6.10.43). Protein groups identified from reverse database hits and common contaminants were removed prior to analysis. Only proteins identified by at least one peptide and quantified by a minimum of three quantification events in at least one experimental group were retained. For global proteome analyses, significantly altered proteins were identified by Welch’s paired *t*-test with permutation-based FDR statistics applied to LFQ intensities. For mitoproteome analyses, significance was assessed using the relative abundance of mitochondria-enriched proteins normalized to their corresponding cellular lysates (n = 4; |log₂ fold change| ≥ 1.58; −log₁₀ *P* value ≥ 2.0). A total of 250 permutations were performed, with the FDR threshold set to 0.05. The S0 parameter was set to 1 to separate background from specifically enriched interactors in the mitoproteome dataset, or to define significantly up- or down-regulated proteins in pairwise global proteome comparisons (Tyanova *et al*, 2016b).

UniprotKB accession codes of protein groups, normalized ratios and significance values are provided in Supplementary Table 1. The mass spectrometry proteomics data have been deposited in the ProteomeXchange Consortium (http://proteomecentral.proteomexchange.org) via the PRIDE partner repository with the dataset identifier PXD057947.

### Lentiviral shRNA screening

A lentiviral shRNA library targeting 192 mitochondrial-associated genes was built using MISSION shRNAs (MilliporeSigma). For each target gene, two validated shRNAs or three non-validated shRNAs (according to the information provided by the manufacturer) were included, resulting in a total of 452 individual lentiviral constructs. Lentiviruses were individually generated for each shRNA by transfection of HEK293T cells as described above. Huh7.5 cells were transduced in 24-well plates with individual lentiviral particles at an MOI of 5 in the presence of 8 μg/mL polybrene. The medium was changed the day after. Forty-eight hours post-transduction, cells were infected with DENV-R2A or ZIKV-R2A reporter viruses at an MOI of 0.05. Viral replication was quantified 48 h post-infection using luciferase assays. Cell viability was assessed independently in 96-well plates on uninfected transduced cells using an MTT assay performed four days post-transduction. Candidate hits were defined as genes whose depletion resulted in a ≤0.5-fold decrease or a ≥1.5-fold increase in reporter virus replication without inducing detectable cytotoxicity.

### Luciferase assays

Viral replication of DENV-R2A and ZIKV-R2A reporter viruses was monitored by quantification of virus-encoded Renilla luciferase (Rluc) activity as before (Anton *et al*., 2021; Chatel-Chaix *et al*., 2015; Sow *et al*., 2023). Infected cells were lysed in 100 μL lysis buffer (0.1% Triton X-100, 25 mM glycylglycine [pH 7.8], 15 mM MgSO4, 4 mM EGTA [pH 8.0], and 1 mM DTT). Rluc activity was measured by adding 150 μL assay buffer (25 mM glycylglycine [pH 7.8], 15 mM MgSO4, 4 mM EGTA [pH 8.0], and 15 mM K2PO4 [pH 7.8]) containing coelenterazine (1.43 μM; Prolume) to 30 μL of cell lysate, as previously described (Ka *et al*, 2021; Kumar *et al*, 2013). Luminescence was quantified using a Spark multimode microplate reader (Tecan).

### Immunofluorescence-based confocal microscopy

Cells were seeded on glass coverslips and infected or transduced as indicated. At the specified time points, cells were fixed, permeabilized, immunostained, and mounted as previously described (Freppel *et al*., 2025). Images were acquired using a Zeiss LSM780 or LSM980 Airyscan 2 confocal microscope at the Confocal Microscopy Core Facility of the INRS Centre Armand-Frappier Santé Biotechnologie. Image processing and analysis were performed using Fiji software. A complete list of antibodies and corresponding dilutions is provided in Supplementary Table 3.

### Live-cell imaging

For infection experiments, Huh7.5 cells grown on glass-bottom dishes were infected with DENV-2 16681s or ZIKV H/PF/2013 at an MOI of 5 and imaged 48 h post-infection. For knockdown experiments, Huh7.5 cells were transduced with lentiviruses expressing the indicated shRNAs and imaged four days post-transduction. Before imaging, cells were washed once with PBS and incubated for 30 min at 37 °C in phenol red-free DMEM supplemented with 10% fetal bovine serum, 1% non-essential amino acids, 1% penicillin-streptomycin (complete DMEM), and LysoTracker Green DND-26 (Thermo Fisher Scientific) at a final concentration of 66.7 nM. Live-cell imaging was performed using a Zeiss LSM980 Airyscan 2 confocal microscope equipped with a 63x objective and an environmental chamber maintained at 37 °C and 5% CO_2_. Time-lapse images were acquired at 1 frame per second for 3 min.

For mitochondria and lysosome co-staining. Huh7.5 cells were washed once with PBS and incubated with 200 nM MitoTracker Red CMXRos (Cell Signaling Technology, #9082) in complete DMEM for 15 min at 37 °C, followed by a wash. Cells were then incubated in complete DMEM containing 75 nM LysoTracker Green DND-26 (Invitrogen, L7526), which was kept in the medium throughout imaging, without washing. Live cells were imaged on a Zeiss LSM 780 confocal microscope using a 63x objective.

### Lysosome tracking analysis

Lysosomal motility was quantified from time-lapse images from living cells (see above) using the TrackMate plugin in Fiji. Lysosomes were detected using the Difference of Gaussian (DoG) detector with an estimated vesicle diameter of 1 μm and no initial thresholding. Tracking was performed using the Simple LAP tracker with a maximum linking distance of 2 μm, a maximum gap-closing distance of 2 μm, and a maximum gap-closing frame gap of 2. No additional filters were applied, as previously described (Walia *et al*, 2024). Following tracking, all data were exported to Microsoft Excel (Microsoft 365) for downstream analyses.

### Proximity ligation assays

Huh7.5 cells were cultured, infected and/or transduced on coverslips. Proximity ligation assays (PLA) were performed as before (Anton *et al*., 2021; Freppel *et al*., 2025). Briefly, coverslips were washed three times with PBS and fixed in 4% paraformaldehyde (PFA) in PBS for 20 min. Following three washes with PBS, coverslips were stored in PBS at 4°C until further processing.

The day of the assay, cells were first permeabilized with 0.2% Triton X-100 for 15 min. PLA was performed using the Duolink PLA Kit (MilliporeSigma) according to the manufacturer’s instructions. Cells were blocked with the supplied blocking buffer for 1 h at 37°C and incubated with the indicated mouse and rabbit primary antibodies for 2 h at room temperature. After washing with Buffer A, coverslips were incubated with the PLUS and MINUS PLA probes for 1 h at 37°C. Following additional washes with Buffer A, ligation was performed for 30 min at 37°C, and signal amplification was carried out for 100 min at 37°C according to the manufacturer’s protocol.

After washing with Buffer B, cells were stained with in-house rat anti-NS3 antibodies (described before (Anton *et al*., 2021)) followed by Alexa Fluor 488-conjugated anti-rat secondary antibodies (Thermo-Fisher). Nuclei were stained by incubating cells for 15 min in 0.01× Buffer B containing DAPI (Life Technologies) at a dilution of 1:10,000. Coverslips were subsequently washed three times with Buffer B, rinsed once with 0.01× Buffer B, and mounted onto glass slides using Fluoromount-G (Southern Biotechnology Associates).

Images were acquired using either an LSM 780 or an LSM 980 Airyscan 2 confocal microscope (Carl Zeiss) at the Confocal Microscopy Core Facility of the INRS Centre Armand-Frappier Santé Biotechnologie.

Intracellular PLA puncta were quantified using Fiji software. Images were converted to 8-bit format prior to analysis. The NS3 channel was used to define the cellular area, and thresholds for the PLA channel were adjusted to exclude nonspecific background signal. PLA puncta were considered positive when the measured area exceeded 0.02 μm² and circularity ranged from 0.02 to 1.00. The number of PLA puncta was determined on a per-cell basis. Identical image acquisition and analysis parameters were applied to all samples within a given experiment.

### Immunofluorescence-based confocal microscopy

Cells were seeded on glass coverslips and infected or transduced as indicated. At the specified time points, cells were fixed, permeabilized, immunostained, and mounted as previously described (Freppel *et al*., 2025). Images were acquired using a Zeiss LSM780 or LSM980 Airyscan 2 confocal microscope at the Confocal Microscopy Core Facility of the INRS Centre Armand-Frappier Santé Biotechnologie. Image processing and analysis were performed using Fiji software. A complete list of antibodies and corresponding dilutions is provided in Supplementary Table 3.

### BMP intensity measurement

BMP signal was quantified from confocal microscopy images using Fiji software. Z-stack images were acquired using a Zeiss LSM980 Airyscan 2 confocal microscope to capture the entire cell volume and were subsequently processed by maximum-intensity projection. Following background subtraction, BMP signal was quantified using the integrated density measurement function in Fiji. A minimum of 50 cells per condition were quantified across three independent biological replicates. Integrated density values were normalized to the corresponding control condition.

### Mitochondrial morphodynamics analysis

Mitochondrial morphology was quantified from confocal microscopy images using the Mitochondrial Analyzer plugin in Fiji, as previously described (Chaudhry *et al*, 2020). Briefly, thresholded mitochondrial images were subjected to automated network analysis to evaluate mitochondrial size, morphology, and branching complexity. Mean area, mean perimeter, aspect ratio, form factor, branch number per mitochondrion, and mean branch length were extracted for downstream analyses.

### Seahorse XF Mito Stress Tests

Mitochondrial respiration was assessed using the Seahorse XF Cell Mito Stress Test (Agilent Technologies) as previously described (Barragan Torres & Chatel-Chaix, 2025). Briefly, Huh7.5 cells transduced with lentiviruses expressing shRNAs targeting PLA2G15 were collected at 4 days post-transduction, resuspended at a density of 2.5 × 10^5^ cells/mL in supplemented DMEM, and seeded at 180 μL per well into an XFe96/XF Pro cell culture microplate (Agilent Technologies). Cells were allowed to adhere overnight before analysis. On the day of the assay, culture medium was replaced with Seahorse XF assay medium supplemented with 10 mM glucose, 1 mM pyruvate, and 2 mM L-glutamine. Cells were then incubated at 37°C in a non-CO₂ incubator for 1 h prior to measurement. Oxygen consumption rate (OCR) was measured using a Seahorse XF Analyzer following the sequential injection of oligomycin, FCCP, and rotenone/antimycin A according to the manufacturer’s protocol. Basal respiration, ATP-linked respiration, maximal respiration, spare respiratory capacity, and non-mitochondrial respiration were calculated from OCR measurements using the Seahorse XF Cell Mito Stress Test Report Generator according to the manufacturer’s recommendations. OCR values were normalized to the total protein content of each condition and expressed relative to the corresponding control condition.

### Targeted lipidomics

For infection experiments, Huh7.5 cells were infected with DENV-2 16681s or ZIKV H/PF/2013 at an MOI of 5, or left uninfected, and collected 48 h post-infection. For knockdown experiments, Huh7.5 cells were transduced with shPLA2G15-1 or shPLA2G15-2-expressing lentiviral particles at an MOI of 8 and collected four days post-transduction. Cells were harvested by trypsinization, washed twice with PBS, and adjusted to a concentration of 2 × 10^6^ cells/mL in 1 mL PBS. Samples were inactivated by ultraviolet irradiation using a CL-1000 Ultraviolet Crosslinker (UVP) at 2400 × 100 μJ/cm² for 3 min. During irradiation, samples were maintained on ice at a distance of 8 cm from the UV source with the tube contents directly exposed to UV light. For infected samples, additional aliquots were retained before and after UV inactivation to confirm viral infectivity and inactivation efficiency by plaque assays. For knockdown experiments, an additional aliquot was collected prior to UV inactivation to confirm PLA2G15 depletion by RT-qPCR. Inactivated cell pellets from four biological replicates were prepared for each condition and submitted to Lipotype GmbH (Dresden, Germany) for targeted lipidomic analyses.

Targeted lipidomic analysis of bis(monoacylglycero)phosphate (BMP) species was performed by LC-MS/MS. Cell suspensions (200 μL) were spiked with 5 ng BMP-d5 (18:1/18:1) (Cayman Chemical, Ann Arbor, USA) as an internal standard. Lipids were extracted using a Folch extraction, followed by evaporation and reconstitution in ethanol. Samples were analyzed using an Agilent 1290 HPLC system with binary pump, multisampler and column thermostat equipped with a Poroshell C18 column (2.1 × 50 mm, 1.9 μm) and a gradient solvent system of aqueous acetate and methanol/isopropanol. The flow rate was 0.4 mL/min and the injection volume was 1 μL. The HPLC was coupled to an Agilent 6470 Triplequad mass spectrometer (Agilent Technologies, Santa Clara, USA). Analysis was performed by multiple reaction monitoring (MRM) in negative mode using at least two mass transitions for each compound. Quantification was performed using calibration curves generated from authentic BMP 18:1_18:1 and LPG 18:1 standards.

Total fatty acid content was quantified by targeted LC-MS/MS analysis. Samples were hydrolyzed for 120 min at 80°C. Aliquots were spiked with BHT and deuterated internal standards consisting of C6:0-d11, C12:0-d23, C18:0-d35, C18:2-d4, C20:4-d11, C20:5-d5, C22:0-d43, C22:6-d5, and C24:0-d4 (10 ng each; Cayman Chemical, Ann Arbor, USA). Methanol was added for protein precipitation and samples were centrifuged prior to analysis. The resulting extracts were analyzed using an Agilent 1290 HPLC system with binary pump, multisampler and column thermostat equipped with a Kinetex C18 column (2.1 × 150 mm, 2.7 μm) and a gradient solvent system of aqueous acetic acid (0.05%) and acetonitrile. The flow rate was 0.4 mL/min and the injection volume was 1 μL. The HPLC was coupled to an Agilent 6470 Triplequad mass spectrometer (Agilent Technologies, Santa Clara, USA). Analysis was performed by multiple reaction monitoring (MRM) in negative mode using at least two mass transitions for each compound. All fatty acids were individually calibrated using Supelco 37-component FAME-Mix (Merck, Darmstadt, Germany) in relation to deuterated internal standards

### Generation of stable NS2B3-expressing cell lines

The cloning of pWPI lentiviral constructs expressing wild-type and inactive DENV2 NS2B-NS3 was reported elsewhere (Chatel-Chaix *et al*., 2015). The coding sequences of ZIKV NS2B3 (from the strain FSS13025) were cloned into AscI/SpeI cassette of the pWPI-puro vector. Lentiviral particles were produced, and Huh7 and Huh7.5 cells were transduced with them as described above. Twenty-four hours post-transduction, cells were selected with puromycin (1.5 μg/mL) to generate stable NS2B3-expressing cell populations. Expression of NS2B3 was confirmed by immunoblotting using anti-NS3 antibodies.

### Structural modeling

The crystal structure of human PLA2G15 (PDB: 4X90) was obtained from UniProt and visualized using PyMOL version 3.1.6.1 (Schrödinger, LLC). Because the deposited structure lacks the N-terminal signal peptide, amino acid numbering was adjusted accordingly during structural analyses. The predicted NS2B3 cleavage motifs (KKT, RRA, and QRS) were mapped onto the PLA2G15 structure, and their solvent accessibility was evaluated using surface representations.

### Mitochondrial protein annotation

Proteins identified in the whole-cell proteome and mitoproteome datasets were compared with the human mitochondrial protein inventory contained in MitoCarta3.0. Protein matching was performed in Microsoft Excel by comparing gene identifiers between each experimental dataset and the MitoCarta3.0 database. Proteins with corresponding entries in MitoCarta3.0 were classified as mitochondrial proteins. The proportion of mitochondrial proteins in each dataset was calculated as the percentage of identified proteins present in the MitoCarta3.0 reference list.

### Gene Ontology enrichment analysis

Functional enrichment analysis was performed using the STRING database and analysis platform. Proteins from the mitoproteome dataset were queried against the Gene Ontology (GO) database to identify enriched cellular components. Statistical significance was determined using the enrichment settings implemented in STRING, using the [correction method] and a significance threshold of [adjusted p-value/FDR cutoff]. The background set consisted of [background dataset].

#### *In vitro* drug treatment

For experiments involving the pharmacological inhibition of protein degradation pathways, cells were treated with 100 nM bafilomycin A1 (MilliporeSigma) or 100 nM epoxomicin (Calbiochem) at 42 h post-infection. Control cells received an equivalent percentage of DMSO. Samples were collected 6 h after treatment *(i.e.*, 48 h post-infection).

For amiodarone-centered experiments, Huh7.5 cells were infected with DENV-2 16681s or ZIKV H/PF/2013 at an MOI of 0.05. Two hours post-infection, cells were treated with 12.5 μM amiodarone hydrochloride (Tocris). Control cells received an equivalent percentage of DMSO. Viral replication was assessed 48 h post-infection by quantification of infectious viral particles and viral RNA levels by plaque assays and RT-PCR, respectively.

### Mouse infection and treatment

All animal experiments were approved by the Institut national de la recherche scientifique (INRS) animal care and use committee. Colony maintenance and infection experiments were conducted under protocols 2311-05 and 2302-04, respectively, approved by the Institutional Animal Care and Use Committee, and were in accordance with AAALAC and Canadian Council on Animal Care (CCAC) guidelines. The IFNAR1-knockout mice used in this study (correspond to strain no. 32045-JAX) are on a C57BL/6 genetic background (C57BL/6 *Ifnar1^−/−^*) and were initially graciously provided by Ulrich Kalinke (Hannover, Germany) (Bourguignon *et al*, 2024; Daugan *et al*, 2016; Lebel *et al*, 2014; Muller *et al*, 1994) to establish a colony at the Laboratoire National de Biologie Expérimentale (LNBE) of INRS. Both male and female mice, ranging between 6 and 15 weeks of age, were used in this study.

Eight-to-ten-week-old C57BL/6 *Ifnar1^−/−^* mice of both sexes were infected intraperitoneally (i.p.) with 100 PFU of ZIKV H/PF/2013 (produced in *Aedes albopictus* C6/36 cells) in a total volume of 100 µL per mouse (with DMEM as vehicle) using a 1 mL U-100 insulin syringe with a 27G needle (EasyTouch, MHC Medical Products, LLC).

Amiodarone hydrochloride (Tocris) was dissolved in DMSO at 10 mg/mL and diluted in sterile saline (0.9% NaCl) immediately before use. Doses were calculated for each animal from the average body weight of its sex group, which was measured daily before each treatment, and were administered intraperitoneally once daily. Mice received amiodarone injections at 40 mg/kg/day on days 4 and 5 post-infection. Seven days post-infection, mice were anesthetized by intraperitoneal injection of a mixture of ketamine/xylazine (at doses of 90 mg/ml and 10 mg/ml, respectively) and sacrificed by intracardiac perfusion with cold 0.9% saline. Brains were removed and transferred immediately to pre-weighed tubes containing 700 µL of ice-cold 1X D-PBS. Brain mass was calculated from the difference in tube weight before and after tissue addition. Brains were then homogenized on ice using a Tissue-Tearor homogenizer (model 985370-07, 120 VAC; BioSpec Products, Bartlesville, OK, USA) with four to six short bursts, until the suspension was homogeneous and milky in appearance. Homogenates were not clarified by centrifugation. Prior to titration, homogenates were vortexed briefly to ensure uniform mixing, and a 200 µL aliquot was collected. Aliquots were serially diluted in culture medium supplemented with 1% penicillin-streptomycin (Life Technologies). Infectious titers were determined by plaque assay on VeroE6 cells using an MEM overlay containing 1% penicillin-streptomycin, as described previously (ref), and expressed as plaque-forming units per mL of homogenate (PFU mL⁻¹). Titers were then normalized to brain mass and reported as PFU per gram of brain tissue.

### PLA2G15 enzymatic activity assay

PLA2G15 activity was measured using the LPLA2 Activity Assay Kit (Echelon Biosciences) according to the manufacturer’s instructions. Brains were homogenized as described above. A 250 µL aliquot of each homogenate was centrifuged at 13,000 rpm for 10 min at 4 °C, and the supernatant was collected and used to measure PLA2G15 enzymatic activity. Total protein concentration was determined from a separate 5 µL aliquot of the homogenate using Protein Assay Dye Reagent (Bio-Rad).

PLA2G15 enzymatic activity was monitored using a kinetic fluorescence-based assay performed in black 96-well half-area plates (Greiner Bio-One) using a Spark multimode microplate reader (Tecan). Fluorescence was measured in top-reading mode with an excitation wavelength of 535 nm (25 nm bandwidth) and an emission wavelength of 595 nm (35 nm bandwidth). Measurements were acquired every 5 min (5 min 1 s interval) over a total kinetic period of 100 min. PLA2G15 activity was calculated from the slope of the exponential phase of the reaction curve and normalized to the total protein content of each sample.

### Statistical analysis

Bar graphs are presented as mean ± standard error of the mean (SEM). Statistical analyses were performed using GraphPad Prism 8 (GraphPad Software). Unless otherwise indicated, experiments were performed with a minimum of three independent biological replicates. Data distribution was assessed for normality before statistical testing, and parametric or non-parametric statistical tests were subsequently applied as appropriate. The statistical test used, the number of biological replicates (n), and P value thresholds are indicated in the corresponding figure legends. Differences were considered statistically significant when P < 0.05.

## ACKOWLEDGEMENTS

We thank Tom Hobman (University of Alberta, Canada), Pei-Yong Shi (University of Texas Medical Branch, USA), Ralf Bartenschlager (University of Heidelberg, Germany), Frederick-Antoine Malette (Université de Montréal, Canada) and Patrick Labonté (Institut National de la recherche Scientifique) for cell lines and flaviviral reverse genetics systems. We are grateful to the European Virus Archive Global (EVAg) and Dr. Xavier de Lamballerie (Emergence des Pathologies Virales, Aix-Marseille University, France) for providing ZIKV original stocks.

L.C.C has received a Research Scholar (Senior) salary support from Fonds de Recherche du Québec-Santé (FRQS; https://doi.org/10.69777/330358). M.B, A.A and N.T have received fellowships from FRQS. O.M and Y.D received fellowships from the Natural Sciences and Engineering Research Council of Canada, and F.C one from the Canadian Institutes of Health Research (CIHR). O.U was awarded by a postdoctoral grant from the Pasteur Network. The Seahorse analyzer was acquired through a young investigator infrastructure grant from the Armand-Frappier Foundation and Institut National de la Recherche Scientifique to L.C.C. The LSM980 confocal microscope at the INRS Confocal Microscopy Core Facility was acquired through infrastructure funding (“Programme de soutien aux organismes de recherche et d’innovation, volet 4: Infrastructures”; PSOv4) from the Government of Quebec to L.C.C. This study was supported by Project grants from the CIHR (#PJT153020 and #PJT470746), awarded to L.C.C.

## SUPPLEMENTAL FIGURE LEGENDS

**Supplemental Figure 1 (A-C)** Volcano plots showing differential protein abundance in mitochondrial-enriched fractions from infected cells compared with mock-infected controls. **(A)** DENV-2 16681s-infected cells versus mock-infected controls. **(B)** ZIKV H/PF/2013-infected cells versus mock-infected controls. **(C)** ZIKV MR766-infected cells versus mock-infected controls. The x-axis represents the log₂ fold change in protein abundance relative to mock-infected cells, and the y-axis represents the −log₁₀ *P* value. Proteins with a log₂ fold change ≥ 0.58 or ≤ −0.58 (corresponding to a 1.5-fold increase or decrease in abundance) and a *P* value < 0.01 were considered significantly enriched or depleted and are highlighted in color. Selected differentially abundant proteins are annotated. PLA2G15 is indicated by the red box

**Supplemental Figure 2 (A)** Representative confocal images of proximity ligation assay between LAMP1 and TOMM20 (PLA) in mock-infected cells, expressing Mito-mTurquoise2 (Cyan) or stained with LysoTracker (green). White arrows indicate PLA-positive puncta associated with mitochondria or lysosomes. Scale bars, 10 μm. **(B, D)** Representative immunoblots of NS3, LAMP1, and LAMP2 expression in mock-, DENV-2-, or ZIKV-infected cells at 24 hpi (B) and 48 hpi (D). ACTB was used as a loading control. **(C, E)** RT-qPCR analysis of TFEB, TFE3, LAMP1, and LAMP2 mRNA levels in mock-, DENV-2-, or ZIKV-infected cells at 24 hpi (C) and 48 hpi (E). Transcript levels were normalized to HPRT and are presented relative to mock-infected cells. Data are presented as mean ± SEM from four to six independent biological replicates. Statistical significance was determined using a Kruskal-Wallis test. *P < 0.05, **P < 0.01

**Supplemental Figure 3 (A)** Cell viability analysis (MTT) of Huh7.5, NHA, and A549 cells following PLA2G15 silencing. Cell viability was assessed in cells expressing a non-targeting shRNA (shNT) or an shRNA targeting PLA2G15 (shPLA2G15) and is presented relative to shNT controls. **(B)** Effect of PLA2G15 depletion on flavivirus replication in NHA and A549 cells. Cells expressing shNT or shPLA2G15 were infected with DENV-2 or ZIKV, and viral titers were determined by plaque assay and normalized to shNT controls. Bars represent mean ± SEM from independent experiments. Statistical significance was determined using a two-tailed Mann-Whitney test. *P < 0.05, **P < 0.01. **(C)** Representative confocal images of mitochondrial morphology in cells expressing shNT, shPLA2G15-1, or shPLA2G15-2. Mitochondria were stained with anti-COXIV (red) and nuclei were stained with DAPI (blue). Thresholded mitochondrial networks used for analysis are shown in the bottom panel. **(D)** Quantitative analysis of mitochondrial morphology in cells expressing shNT, shPLA2G15-1, or shPLA2G15-2. Mitochondrial area, perimeter, aspect ratio, form factor, number of branches per mitochondrion, and mean branch length were quantified from thresholded images. Box plots show the median, interquartile range, and minimum-to-maximum values. Statistical significance was determined relative to shNT controls using a Kruskal-Wallis test. *P < 0.05, **P < 0.01, ***P < 0.001, ****P < 0.0001.

**Supplemental Figure 4 (A)** Targeted lipidomic analysis of bis(monoacylglycero)phosphate (BMP) species in cells expressing shNT, shPLA2G15-1, or shPLA2G15-2. The relative abundance of individual BMP species is presented as fold change relative to shNT control cells. Bars represent mean ± SEM from four independent experiments. Statistical significance was determined using one-way ANOVA with comparisons to shNT control cells. *P < 0.05, **P < 0.01, ***P < 0.001. **(B)** Representative immunoblots showing PLA2G15, LAMP1, and LAMP2 protein expression in shNT and shPLA2G15 cells. ACTB was used as a loading control. Quantification of TFEB, TFE3, LAMP1, and LAMP2 mRNA levels was performed by RT-qPCR in shNT and shPLA2G15 cells. Transcript levels were normalized to HPRT and are presented relative to shNT cells. Bars represent mean ± SEM from four to five independent experiments. *P < 0.05.

**Supplemental Figure 5 (A)** Representative confocal images of mitochondrial morphology in cells expressing shNT, shMFN2, or shDRP1. Mitochondria were stained with anti-COXIV (red) and nuclei were stained with DAPI (blue). Representative thresholded mitochondrial networks generated from the corresponding images and used for analysis are shown in the bottom panel. **(B)** Quantification of mitochondrial morphology in cells expressing shNT, shMFN2, or shDRP1. Mitochondrial area, perimeter, aspect ratio, form factor, number of branches per mitochondrion, and mean branch length were quantified from thresholded images. Box plots show the median, interquartile range, and minimum-to-maximum values. Statistical significance was determined relative to shNT controls using a Kruskal-Wallis test. *P < 0.05, **P < 0.01, ***P < 0.001, ****P < 0.0001. **(C)** Basal respiration, ATP production-linked respiration, and maximal respiration were measured in shNT and shPLA2G15 cells using the Seahorse XF Cell Mito Stress Test. Oxygen consumption rates (OCR) are presented as fold changes relative to shNT cells. Bars represent mean ± SEM from three independent experiments.

**Supplemental Figure 6 (A)** Targeted lipidomic analysis of bis(monoacylglycero)phosphate (BMP) species in mock-, DENV-2-, and ZIKV-infected cells. The relative abundance of individual BMP species is presented as fold change relative to mock-infected cells. Bars represent mean ± SEM from four independent experiments. Statistical significance was determined using one-way ANOVA with comparisons to shNT control cells. *P < 0.05, **P < 0.01, ***P < 0.001. **(B)** Targeted analysis of total fatty acid abundance in mock-, DENV-2-, and ZIKV-infected cells. The relative abundance of selected fatty acid species is presented as fold change relative to mock-infected cells. Bars represent mean ± SEM from four independent experiments. Statistical significance was assessed relative to mock-infected cells. *P < 0.05. **(C)** Heatmap showing changes in total fatty acid composition in DENV-2- and ZIKV-infected cells relative to mock-infected controls. Color intensity represents log₂-transformed fold changes in fatty acid abundance. Statistical significance was assessed using a Kruskal-Wallis test.*P < 0.05, **P < 0.01.

**Supplemental Figure 7 (A)** RT-qPCR analysis of PLA2G15 mRNA levels in mock-, DENV-2-, and ZIKV-infected cells at 24 hpi. Transcript levels were normalized to HPRT and are presented relative to mock-infected cells. Bars represent mean ± SEM from four independent experiments. **(B)** Representative immunoblot showing NS3 and PLA2G15 protein levels in mock-, DENV-2-, and ZIKV-infected cells at 24hpi. ACTB was used as a loading control. Quantification of PLA2G15 protein levels is shown relative to mock-infected cells. Bars represent mean ± SEM from four independent experiments. **(C)** Representative immunoblot showing NS3 and PLA2G15 protein levels in mock-, DENV-2-, and ZIKV-infected cells treated with DMSO, bafilomycin A1 (BafA1), or epoxomicin (Epox). ACTB was used as a loading control. **(D)** Quantification of PLA2G15 protein levels from the experiment shown in (C). Protein abundance is presented relative to mock-treated cells. Bars represent mean ± SEM from four independent experiments. Statistical significance was assessed using a Kruskal-Wallis test.*P < 0.05, **P < 0.01, ***P < 0.001. **(E)** Representative immunoblots of cells expressing HA-tagged wild-type (WT) PLA2G15 or the indicated PLA2G15 mutants and infected with DENV-2 or ZIKV. HA-tagged PLA2G15 proteins were detected using an anti-HA antibody. NS3 expression was used to monitor infection, and VCP served as a loading control. **(F)** Representative confocal images showing the subcellular localization of HA-tagged PLA2G15 mutants. HA-tagged proteins were detected with an anti-HA antibody (green), NS4B is shown in red, and nuclei were stained with DAPI (blue). **(G)** Quantification of ZIKV titers in cells expressing WT or mutant HA-tagged PLA2G15 proteins. Viral titers are presented as fold change relative to pWPI control cells. Bars represent mean ± SEM from four independent experiments.

**Supplemental Figure 8 (A)** Representative confocal images of cells expressing pWPI, WT-HA, S198A-HA, RRA mut-HA, QRS mut-HA, or 3X mut-HA. HA-tagged PLA2G15 proteins were detected with an anti-HA antibody (green), BMP was detected using an anti-BMP antibody (red), and nuclei were stained with DAPI (blue). **(B)** Quantification of BMP signal intensity in cells expressing WT-HA or the indicated PLA2G15 mutants. BMP abundance was determined by measuring the integrated density of the BMP signal. Box plots show the median, interquartile range, and minimum-to-maximum values. Statistical significance was assessed using a Kruskal-Wallis test. ***P < 0.001, ****P < 0.0001, and ns, not significant.

## SUPPLEMENTARY INFORMATION

**Supplementary Table 1.** Mass spectrometry analysis of whole cell extracts and purified mitochondria from control, DENV- and ZIKV-infected Huh7.5 cells.

**Supplementary Table 2.** RNA interference screening of mitoproteome hits for a role in replication of DENV-R2A and ZIKV-R2A in Huh7.5 cells.

**Supplementary Table 3.** Antibodies used in this study.

| **Target** | **Host species** | **Supplier** | **Catalog number** | **Application** | **Dilution** |
|---|---|---|---|---|---|
| COX IV | Rabbit | Cell Signalling Technology | 4850S | WB; IF | 1:1000; 1:200 |
| PLA2G15 | Mouse | Santa Cruz Biotechnology | sc-376078 | WB | 1:500 |
| ALDH1B1 | Rabbit | Thermo Fisher | 22220-1-AP | WB | 1:1000 |
| BMP | Mouse | Cedarlane (Echelon Biosciences Inc) | Z-PLBPA-100UG | IF | 1:150 |
| NS3 | Rat | Homemade (Medimabs) | N/A | WB; IF | 1:2000; 1:500 |
| ACTB | Mouse | MilliporeSigma | A5441 | WB | 1:20000 |
| HA | Mouse | MilliporeSigma | H3663 | WB; IF | 1:2000; 1:1000 |
| VCP | Rabbit | Abcam | ab109240 | WB | 1:1000 |
| LAMP1 | Mouse | Santa Cruz Biotechnology | sc-18821 | WB; PLA | 1:1000; 1:100 |
| LAMP2 | Mouse | Cedarlane (Proteintech) | 66301-1-IG-150UL | WB | 1:1000 |
| TOMM20 | Rabbit | Cell Signalling Technology | 42406S | PLA | 1:100 |

**Supplementary Table 4.**
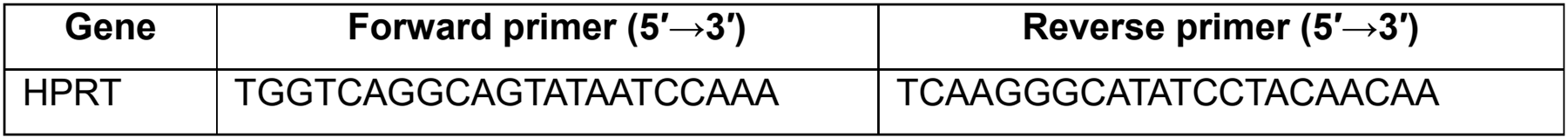
Primers used for RT-qPCR assays.

