## Supplementary Figures for "A mitoproteomic profiling of flavivirus-infected cells unveils the proviral role of PLA2G15 by altering lysosomal dynamics and lipid metabolism"

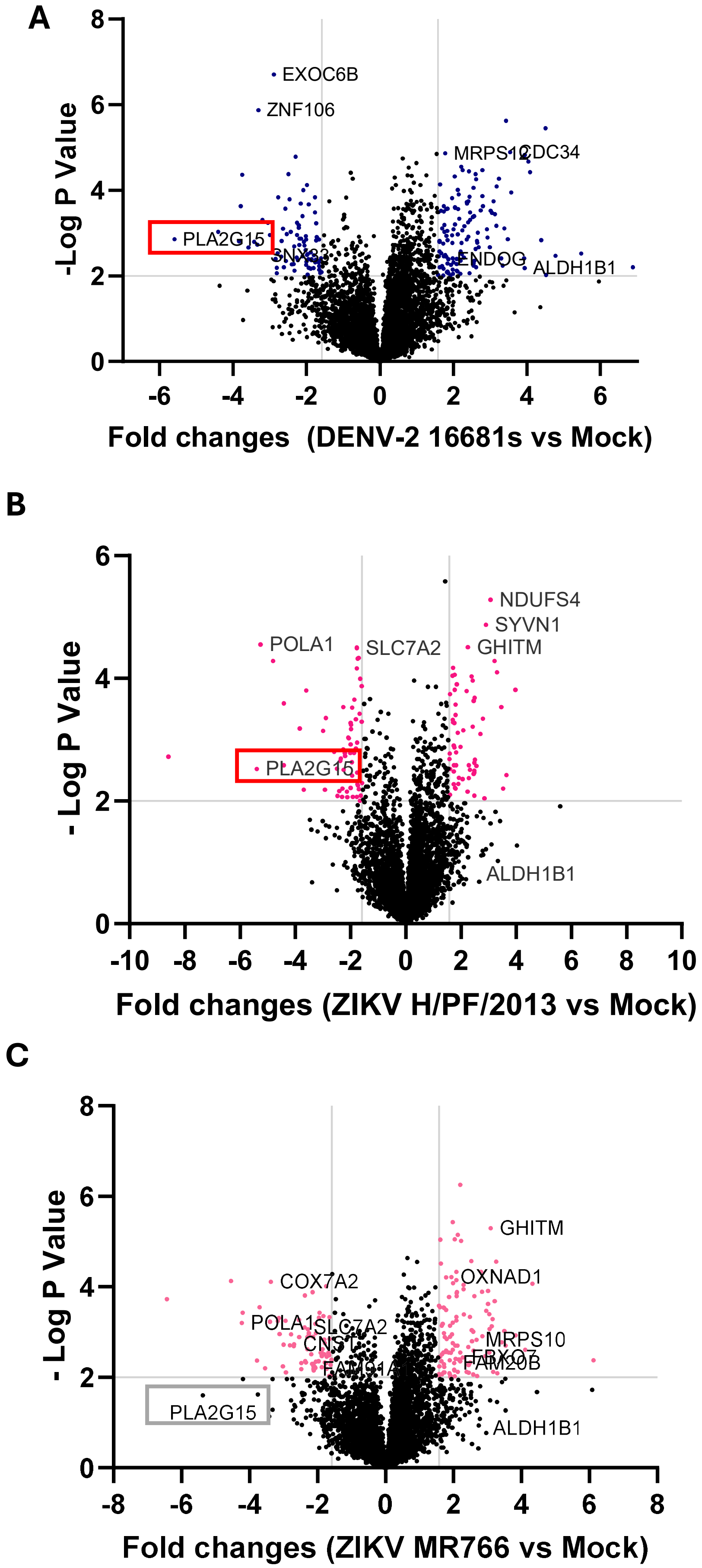


**Supplemental Figure 1**

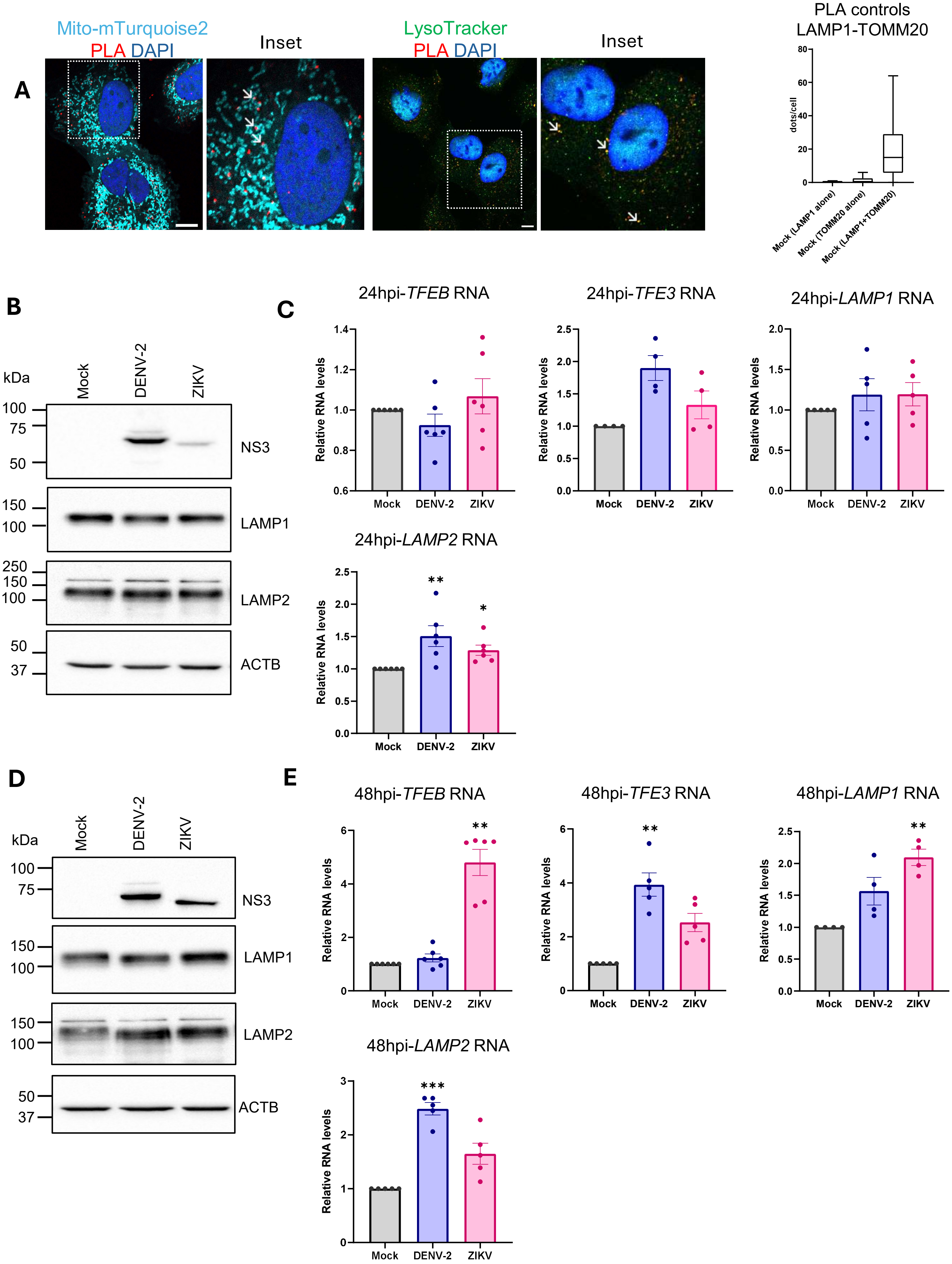


**Supplemental Figure 2**

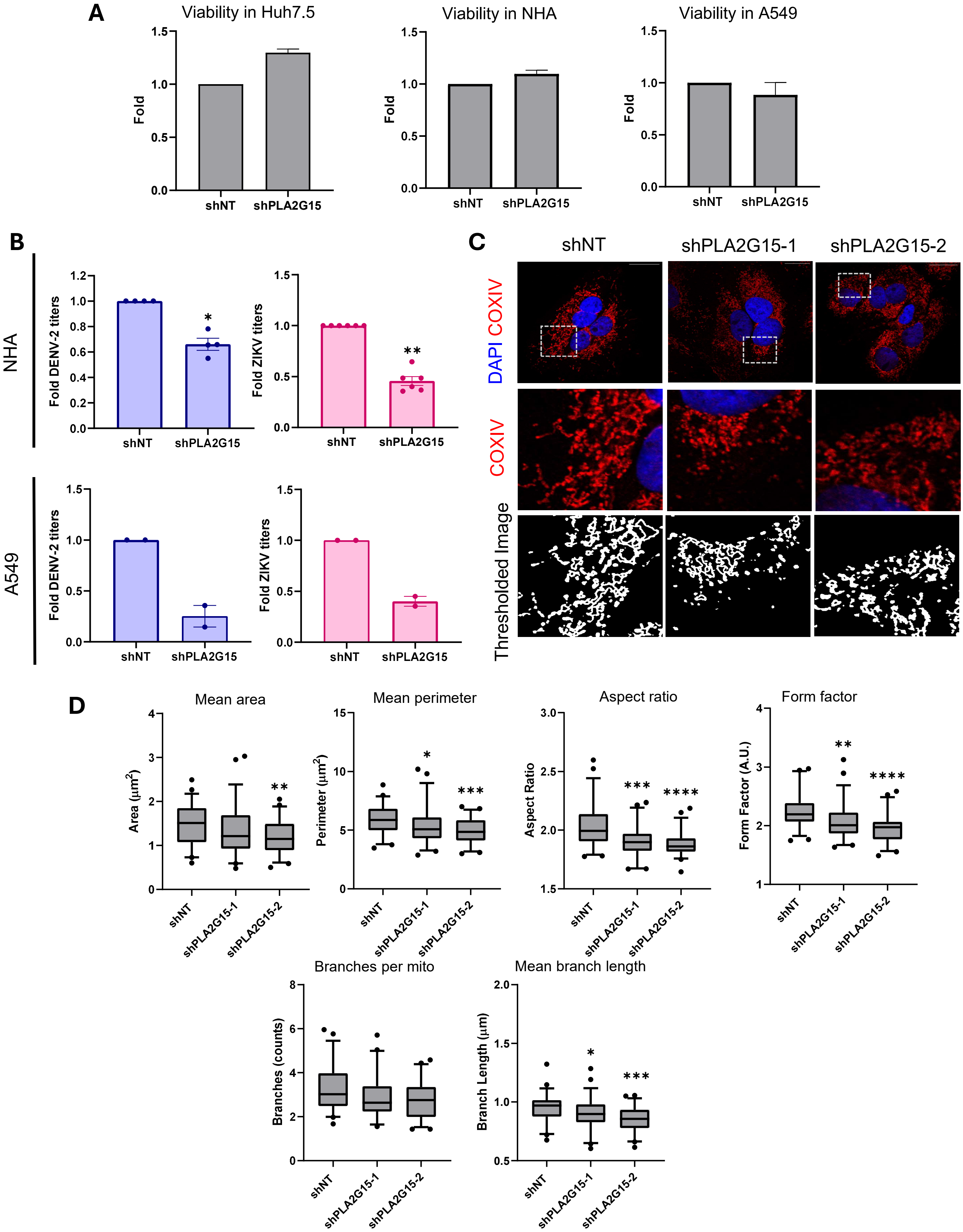



**Supplemental Figure 3**

**A**

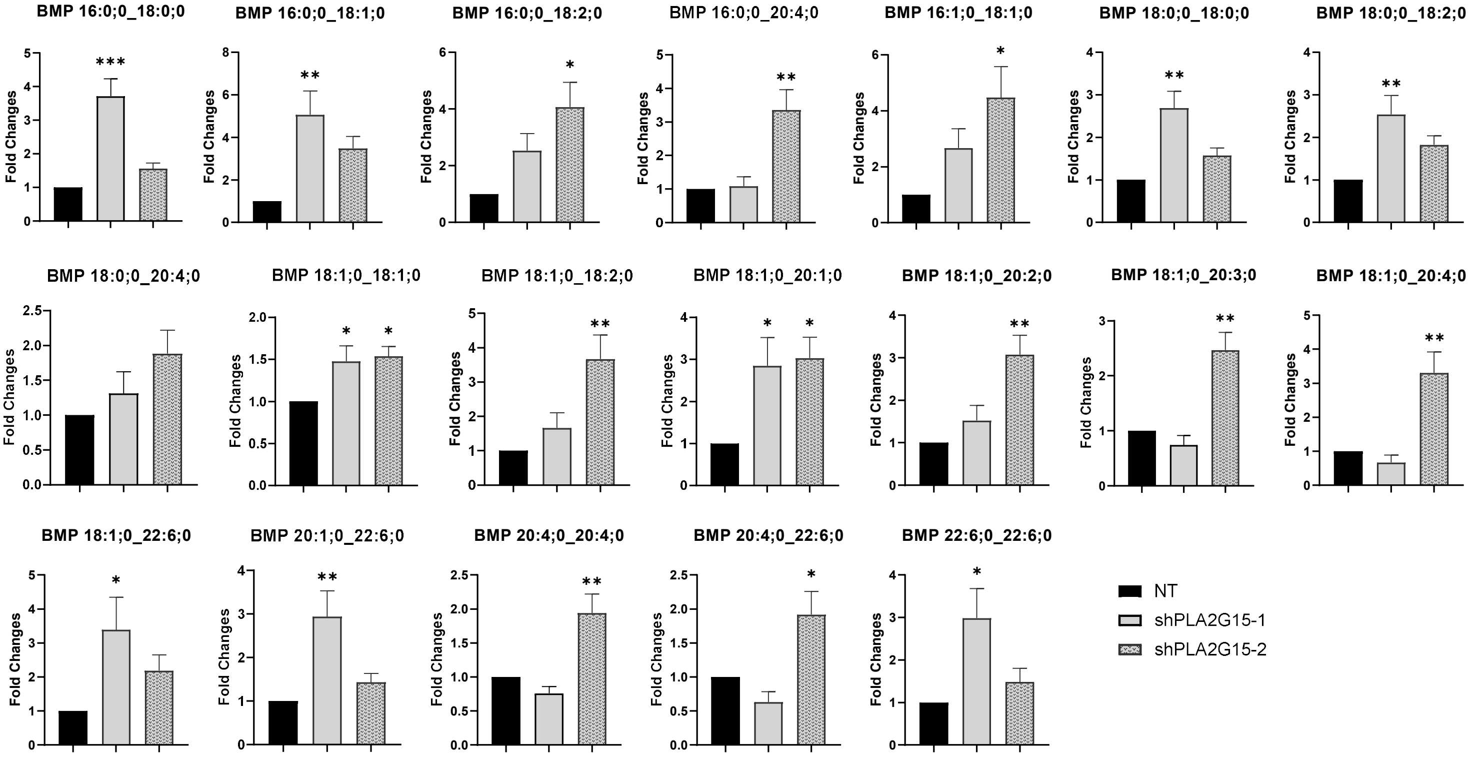


**B**

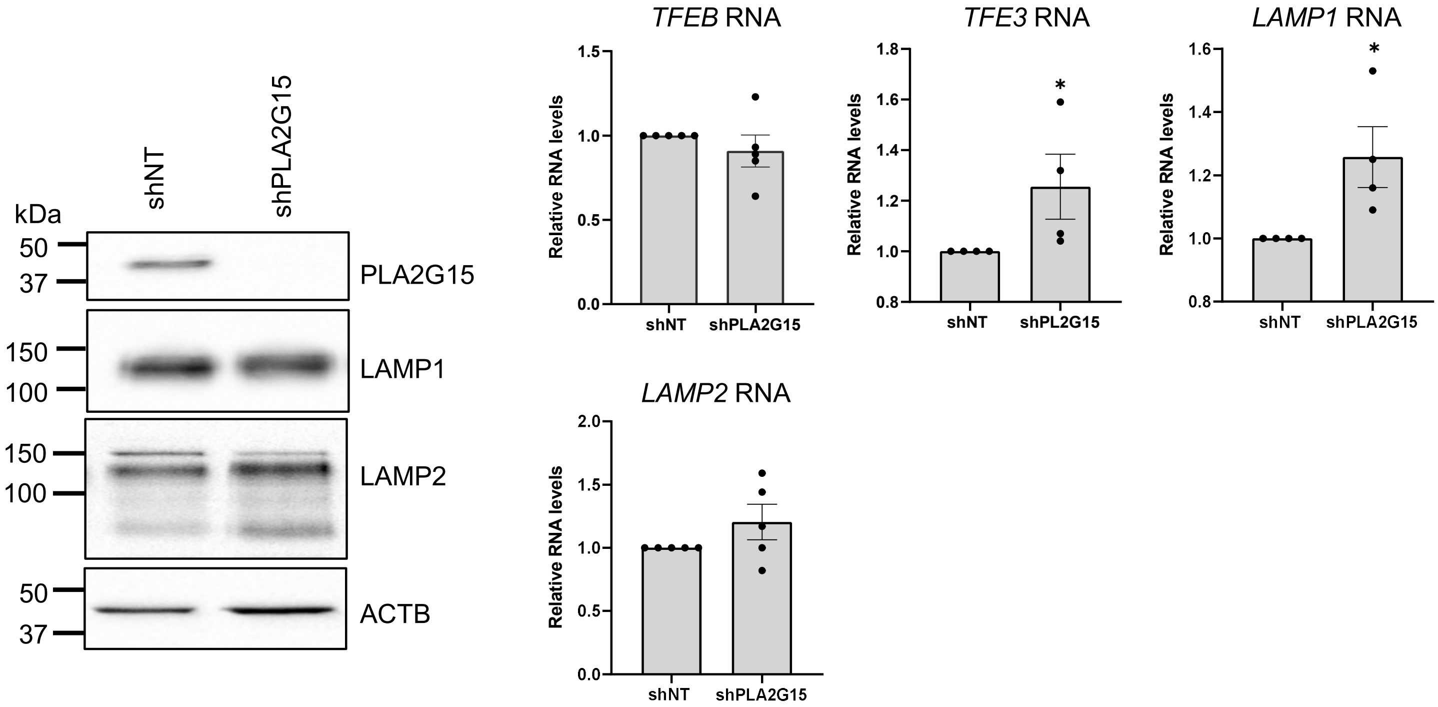


**Supplemental Figure 4**

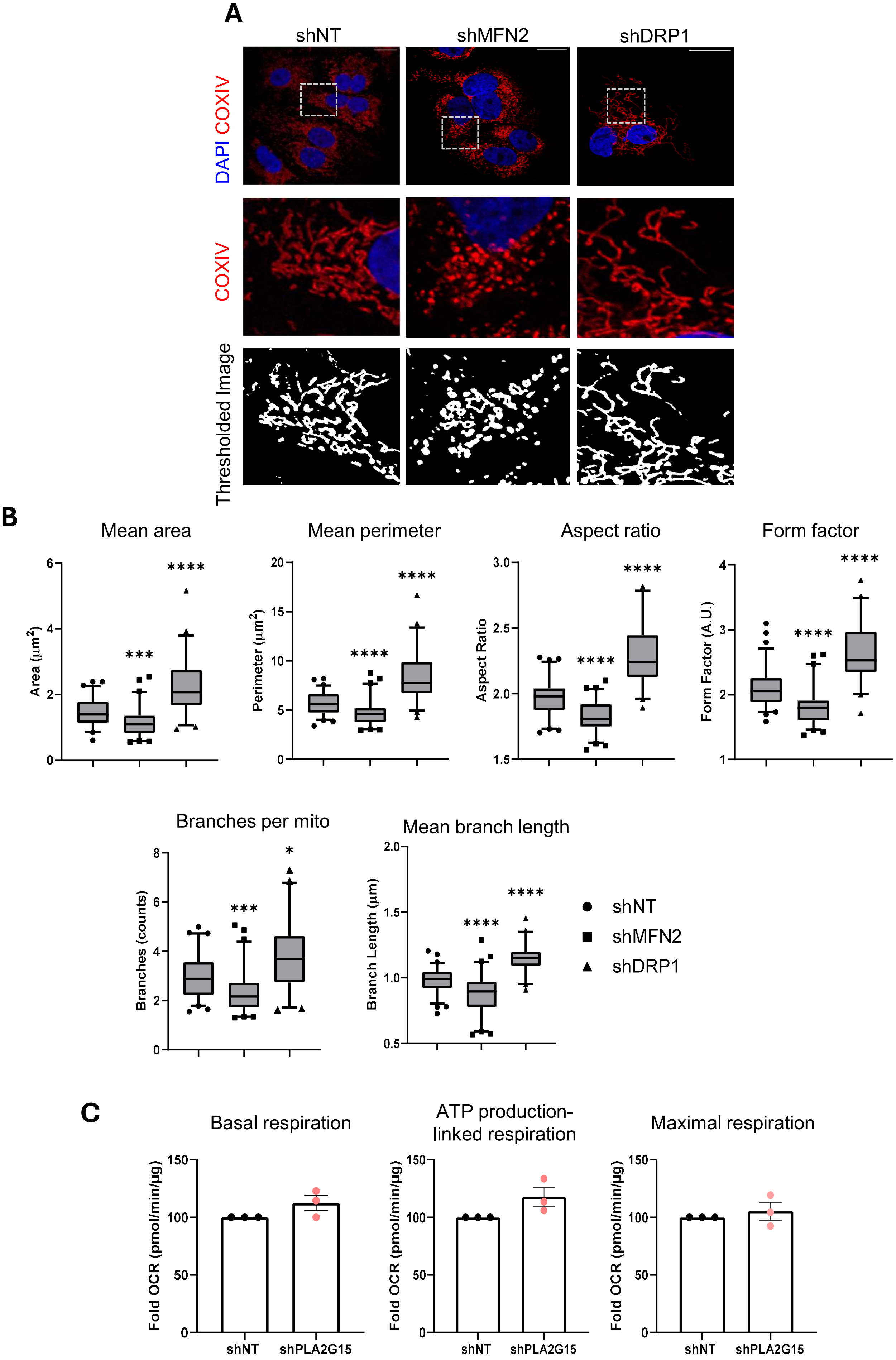


**Supplemental Figure 5**

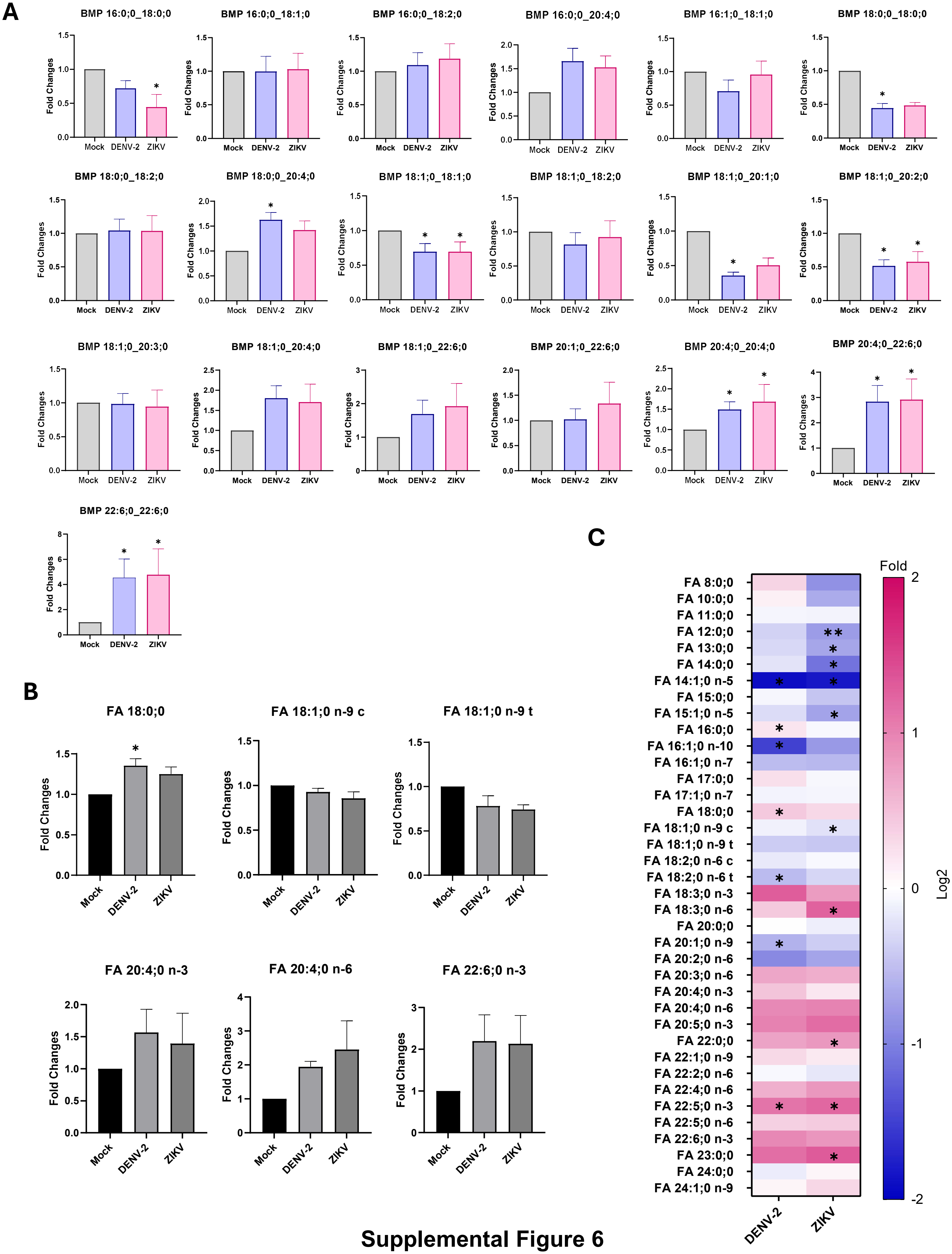


**Supplemental Figure 6**

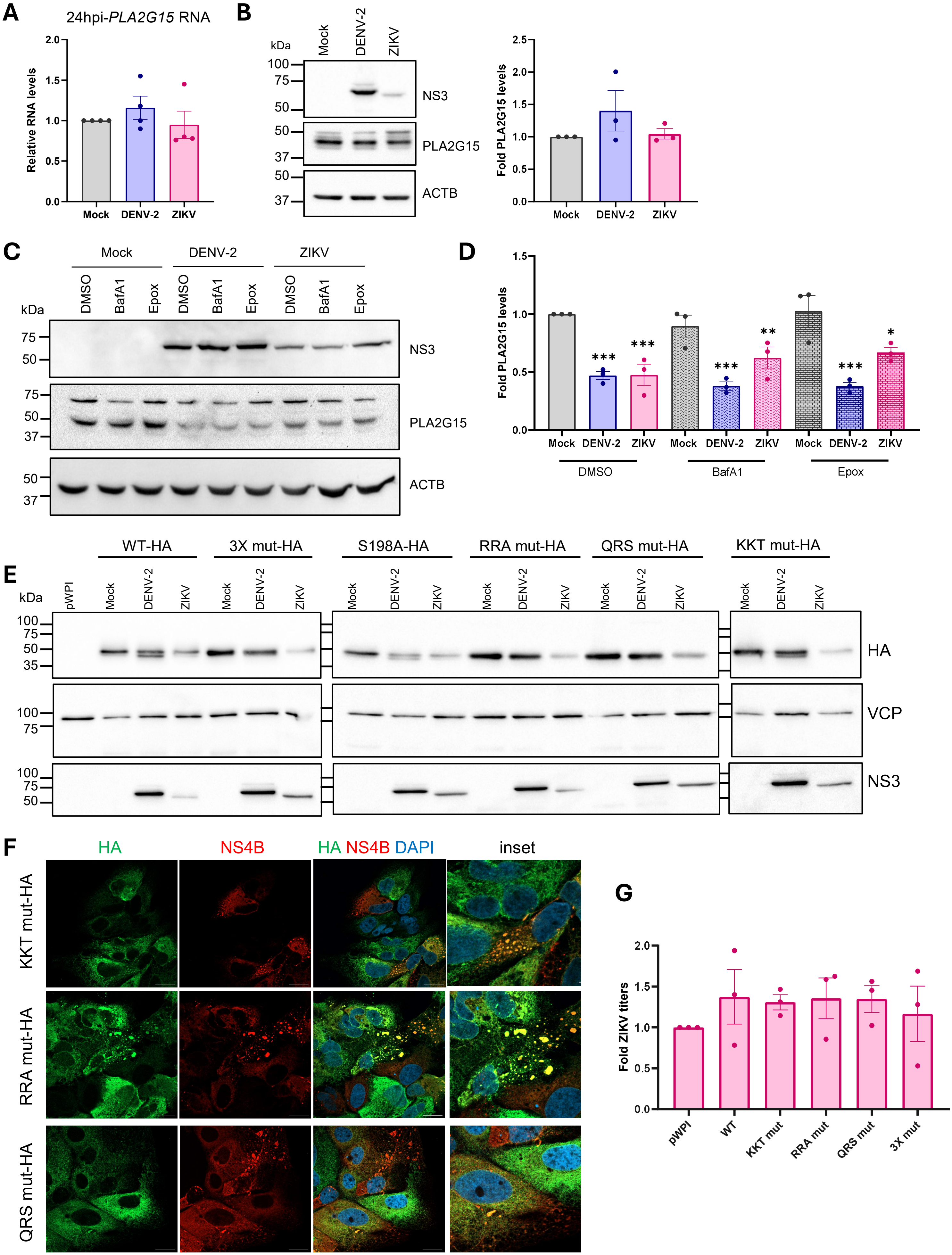


**Supplemental Figure 7**

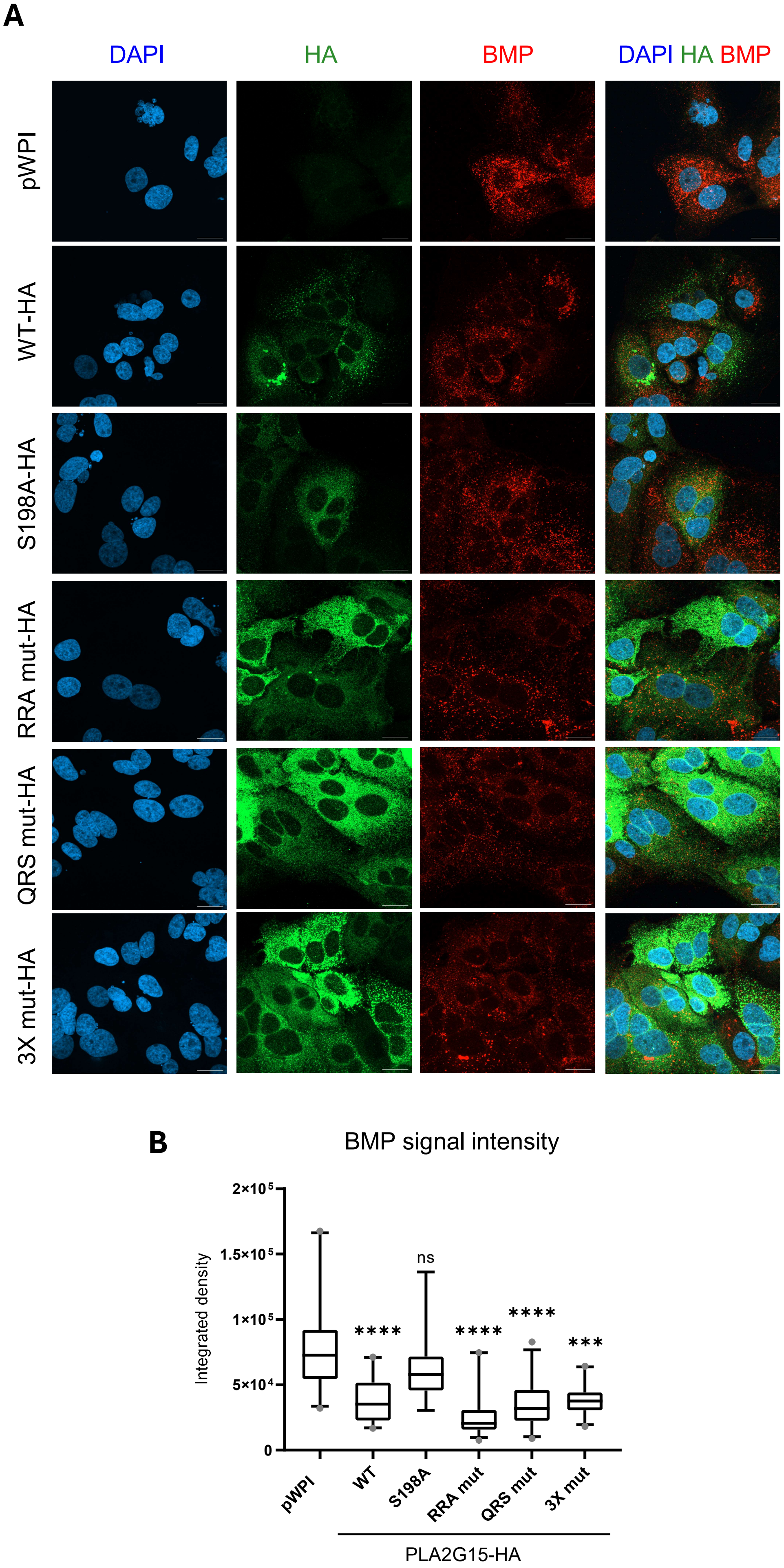


**Supplemental Figure 8**
